# All you always wanted to know about the tree sequence and why the length-biased coalescent matters

**DOI:** 10.64898/2026.12.18.775292

**Authors:** Abdelmajid Omarjee, Elise Kerdoncuff, Guillaume Achaz, Amaury Lambert

**Author notes:** both authors equally contributed to this work (Abdelmajid Omarjee, Elise Kerdoncuff).

## Abstract

Due to recombination, the gene genealogy *T* (*x*) at genomic position *x*, of an aligned sample of *n* homologous DNA sequences, varies with *x* (continuous). We call (*T* (*x*); *x* ≥ 0) the (continuous) tree sequence and denote by *ρ* and *μ* the rates of recombination, and of mutation, per population-scaled unit of time and unit of genome span. The sequentially Markovian coalescent makes the simplifying assumption that (*T* (*x*); *x* ≥ 0) is Markovian as a function of *x*: the tree sequence is constant over genomic intervals, called non-recombined segments, and changes through a prune-and-regraft transition mechanism, which comes in two flavors, called SMC and SMC’; the span of a non-recombined segment supporting a tree *T* is exponentially distributed with parameter *ρλ*(*T*), where *λ*(*T*) denotes the total edge length of *T* (up to most recent common ancestor). Starting with *T* (0) drawn from the law **P** of the coalescent with possibly time-inhomogeneous coalescence rates (due to variable population size), we rigorously show that, under both SMC and SMC’, for any fixed *x, T* (*x*) still follows **P**. Conditional on *x* being polymorphic, *T* (*x*) follows the law **P** biased by *λ*, or length-biased coalescent, denoted **P**^*⋆*^. For *i* ≥ 1, the *i*-th non-recombined segment supports a unique genealogy *T*_*i*_ and harbors *S*_*i*_ polymorphic sites. We show that *S*_*i*_ is independent of *T*_*i*_ and geometrically distributed with expectation *μ/ρ*, and that the discrete tree sequence *T*_*i*_ has stationary law equal to **P**^*⋆*^.

We use ergodicity of the discrete tree sequence to prove general results on the statistics of the alignment measured as genome-wide averages. We illustrate these results in the case of a constant population size, with simulations applied to the time to most recent common ancestor, and to the frequency spectrum of single mutants (SFS) and of double mutants (DMFS).

## 1 Introduction

Routine sequencing of large genomes has driven the field of population genetics to fully acknowledge recombination as a fundamental component of evolution, alongside mutation, genetic drift and selection. Under the neutral model (Kimura, 1983) and leaving aside selection, recombination can be incorporated into the standard coalescent (Hudson, 1983), culminating in the so-called *Ancestral Recombination Graph* (ARG) (Griffiths and Marjoram, 1996, 1997; Simonsen and Churchill, 1997; Wiuf and Hein, 1999a). This beautiful structure explicitly couples coalescent trees at different genomic positions, but is particularly difficult to handle.

Major breakthroughs in theory, statistics and algorithmic have transformed the ARG from a complex mathematical object to a collection of extremely performant programs (e.g. PSMC Li and Durbin, 2011, MSMC Schiffels and Durbin, 2014, ARGWeaver Rasmussen *et al*., 2014, tsinfer Kelleher *et al*., 2019, relate Speidel *et al*., 2019, *SINGER* Deng *et al*., 2025) and their applications to data which led to amazing results regarding archaic human evolution (e.g. Prüfer *et al*., 2014) and more generally larger patterns of biodiversity (Wilder *et al*., 2023).

Hereafter, we meticulously clarify the theoretical relationships between classical coalescent theory (locus-based) and the genome-wide ARG (genome-based) unveiling important properties and their practical implications.

Classical coalescent theory (Hein *et al*., 2004; Wakeley, 2009) has finely characterized the genealogical tree that relates *n* haploid sequences sampled from a theoretical population of size *N* . Practically, the homologous genetic material hosted by the different individuals is represented by a Multiple Sequence Alignment (MSA), where each row is a sequence (1 individual in a haploid population) and each column is a homologous position, or site.

The coalescent was initially derived as the limit as *N* → ∞ of a Wright-Fisher population with constant size *N* (Ishida and Rosales, 2020) (discrete non-overlapping generations with uniform assignment of the *N* individuals of each generation to their unique parent) with appropriate rescaling of time, expressed in units of *N* generations (Kingman, 1982a,b). The resulting genealogy, called Kingman coalescent, was later shown (MÖHLE, 1998) to be also one of the possible limits in a much larger class of neutral population models, known as Cannings exchangeable models (Cannings, 1974), including cases when population size is varying across generations. In the absence of recombination, the number *k*_*t*_ of lineages, at time *t* backwards, ancestral to the *n* sequences sampled at the present (*k*_0_ = *n*), decreases sequentially by one as coalescence events merge them by pair until they reach their *most recent common ancestor* (MRCA), at the first time *t* when *k*_*t*_ = 1.

As each edge of the tree represents a lineage evolving over generations, neutral mutations occurring at each generation, and generating the polymorphic sites in the MSA, can be superimposed as “decorations” to the coalescent tree. Because trees cannot be observed in real data, much work has been done to derive properties of the polymorphic sites, such as their abundance (Watterson, 1975), the expected difference between sequences (Tajima, 1983) or the abundance of polymorphic sites as a function of their frequency in the sample (Fu, 1995).

Recombination (which can occur at each generation between any given pair of adjacent sites) has been incorporated into the coalescent framework by the pioneering derivations of Hudson (Hudson, 1983; Hudson *et al*., 1990). In the presence of recombination, the number of lineages ancestral to the sample is no longer monotonically decreasing. Indeed, as recombination is a forward-time merging event of two ancestral haploid sequences, it duals with a backward-time split event of the resulting mosaic sequence. Consequently, the occurrence of a past recombination event breaks ancestral sequences into two different ancestral pieces, left and right of the position where the past recombination event occurred. These two pieces were physically inherited from two different ancestral chromosomes, carried by two different ancestral individuals. Because each piece has its own lineage, the number of ancestral lineages increases by 1 upon recombination. Neglecting the covariation caused by the coupling of ancestries through a unique pedigree, the two new lineages are typically assumed to become independent (Diamantidis *et al*., 2024).

The *Ancestral Recombination Graph* (Griffiths and Marjoram, 1996, 1997; Simonsen and Churchill, 1997; Wiuf and Hein, 1999a) is the name of the structure encapsulating all knowledge of the resulting complex intermingled genealogies at all loci. A realization of the ARG can be constructed step by step backward in time, following the different types of events, as was proposed originally by Hudson (1983) and implemented in *ms* or more recently in *msprime* (Kelleher *et al*., 2016). Alternatively, when the ARG is explored site by site along the sequence, it reduces to the succession, called a *tree sequence*, of genealogical trees at successive sites of the MSA. ARGs constructed with either of the two algorithms have the same mathematical properties.

Indeed, it is convenient to represent the ARG as the sequence of trees along the MSA, as each stretch of adjacent sites for which no past recombination has occurred since their MRCA shares the same genealogy. Here, we name these stretches *non-recombined segments*, or simply *segments*, acknowledging that they were qualified by various adjectives in the literature such as Homogenic (Fisher, 1949; Stam, 1980), Identical By Descent (Malécot, 1948; Sved, 1971; Stam, 1980), Ancestry blocks (Tang *et al*., 2006) or Recombination Free blocks (Kerdoncuff *et al*., 2020).

When the recombination rate is very small, all sites of the chromosome support the same tree; when it is very large, there is a different tree at every site of the MSA. For realistic recombination rates, the same tree represents the genealogy of a stretch of adjacent sites, and the representation as a tree sequence becomes particularly useful. Importantly, one can easily generate the tree sequence from the ARG and conversely the ARG can be reconstructed from the tree sequence, provided that it includes the necessary information. However, providing a clear representation of the complete ARG of an MSA or of its associated tree sequence is highly challenging, especially for large sample sizes (*n* ≫ 2) or long sequences (*L* ≫ 1), as many past recombination events have occurred and many past lineages have to be considered.

Approximating the tree sequence by ignoring long-range dependencies over the MSA can massively alleviate the computational burden. The *Sequential Markov Coalescent* (SMC) is an especially popular efficient approximation in this direction, proposed by (McVean and Cardin, 2005) and then refined by (Marjoram and Wall, 2006). In the SMC process, trees are also sequentially constructed segment after segment, but only considering the tree of the previous segment. The construction process is consequently blind to all previously encountered trees, except the last one. It hence becomes a simple Markov chain along the MSA, that generates the tree of segment *i* + 1 from the sole knowledge of the tree of segment *i*. A number of extensions of this general principle has then been proposed such as considering not only the last, but several previous trees (Chen *et al*., 2009; Shlyakhter *et al*., 2014; Loay *et al*., 2026) or generalizing the process to non-binary Multiple Merger Coalescents (Korfmann *et al*., 2024).

In addition to being an efficient tool to generate genealogies along the chromosome, the SMC approximation also paved the way for a pedagogical clarification, turning the complex ARG into a more accessible tree sequence that is easily visualized and interpreted.

Here, we focus on the mathematical properties of the tree sequence, under two sequential Markovian coalescents, SMC and SMC’ (McVean and Cardin, 2005; Marjoram and Wall, 2006), and show how they mathematically connect to the coalescent and to its length-biased version. The mathematical results presented here are primarily novel, although a few are established findings, sometimes formalized here for the first time, compiled from the diverse literature (Griffiths and Marjoram, 1996; Wiuf and Hein, 1999a,b; McVean and Cardin, 2005; Marjoram and Wall, 2006; Eriksson *et al*., 2009; Li and Durbin, 2011; Carmi *et al*., 2014; Deng *et al*., 2021, 2025; Terhorst, 2026). We exemplify our approach by predicting genome-wide averages of several statistics of trees (time to MRCA, Frequency Spectrum of single and of double mutants), computed by either summing over non-recombined segments, or over genomic positions in the MSA, and express the predicted value by several means (considering a forest of independent coalescent trees and/or a uniform mutation, and/or measuring branch lengths).

## 2 Model

We now introduce the model by starting from population size dynamics and gradually adding the three layers of stochasticity: coalescent, mutation, and recombination. Throughout this paper, we use the term *span* to refer to genomic distances and the term *length* to refer to genealogical edge (branch) lengths, measured in units of (population-scaled) time.

### 2.1 The coalescent with variable population size

We denote by *N*_*e*_ the effective size of the population but we place ourselves in a general setting where the population size can fluctuate on a timescale of *N*_*e*_ generations while remaining of order *N*_*e*_. More specifically, we assume that *k* generations in the past, the population size was 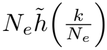, where 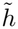 is a piecewise continuous function.

We now measure time in units of *N*_*e*_ generations, so that by merely writing *k* = *N*_*e*_*t*, the population size *N* (*t*) at (backward) time *t* equals 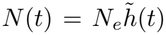. For example, a constant population size corresponds to 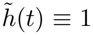, in which case *N* (*t*) = *N*_*e*_ for all *t* ≥ 0. We will also (and mostly) use the notation 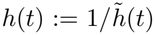. As is standard in population genetics, several results below hold rigorously only in the limit *N*_*e*_ → ∞; we therefore regard *N*_*e*_ as large.

Throughout the article, we will consider a random sample of *n* haploid individuals taken uniformly at time 0 from the population, assumed panmictic. In the absence of recombination, the genealogy of this sample is unique and follows the standard time-inhomogeneous coalescent with *n* tips. We will denote this genealogy by *T* , where time is measured in units of *N*_*e*_ generations.

Then at time *t* backwards, any given pair of lineages independently coalesces at rate

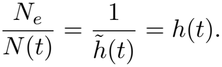

We denote by **P** the corresponding law on genealogies. Let *τ* be a realization of a tree with *n* labelled tips, specified by its topology and its coalescence times 0 = *t*_*n*+1_ *< t*_*n*_ *< t*_*n*−1_ *<* …*< t*_2_. Then the density of *T* at *τ* is given by

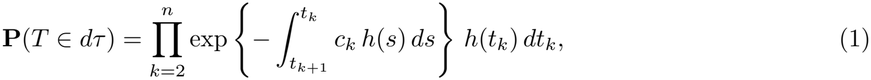

where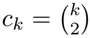.

We will denote by *λ*(*T*) the total edge length of *T* , in units of *N*_*e*_ generations, up to the most recent common ancestor, namely the sum of the lengths of all edges except the root edge. In the notation of (1),

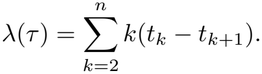

We also introduce the mutation rate *u* and the recombination rate *r*, both per generation and per unit of sequence span, assuming no temporal or genomic variation of these rates. The *population-scaled* rates are defined as

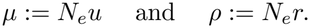

### 2.2 Mutations

The positions where a mutation occurs are called *polymorphic sites* or *segregating sites*. We adopt the infinite-sites approximation, so that mutations do not occur more than once at the same site, and each segregating site is bi-allelic. This can be achieved by assuming that the sequence is continuous: when time is measured in units of *N*_*e*_ generations, over a time interval *dt*, the probability of a mutation hitting a segment of span *dl* is *μ dt dl*.

In the absence of recombination (*ρ* = 0), the sample has a unique genealogy *T* . Conditional on *T* , the probability of observing a polymorphic site in a segment of span *dl* is *μλ*(*T*) *dl*, so the number of mutations falling on a stretch of span *l* of the alignment is a Poisson random variable with parameter *μlλ*(*T*).

We now introduce the length-biased coalescent and connect it to the law of the coalescent conditioned on carrying a mutation.

### 2.3 The length-biased coalescent

#### Definition 2.1.

*We define the* ***length-biased*** *version of the coalescent, denoted* **P**^*⋆*^, *by*

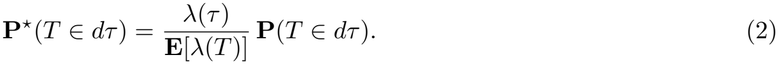

*Otherwise said, for any functional F of trees*,

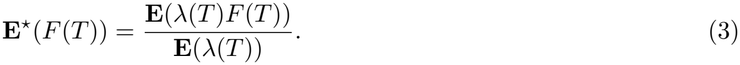

*Sampling trees under the distribution* **P**^*⋆*^ *can be done as follows: sample a large number of trees under* **P**, *weight each tree proportionally to its total length, then resample accordingly (see Figure 2)*. *Longer trees are more likely under* **P**^*⋆*^.

The first example of a naturally length-biased tree is the tree at a polymorphic position.

#### Proposition 2.1.

*If at a fixed position x, the genealogy T* (*x*) *has distribution* **P**, *then conditional on the site* (*x, x* + *dx*) *being polymorphic, the distribution of T* (*x*) *is the length-biased law* **P**^*⋆*^. *This shows that observing only one position and observing that it is polymorphic biases the law of the tree at this position*.

*Proof*. Consider a genomic stretch of span *l* of the alignment, let *T* denote its common genealogy and *S* denote the number of polymorphic sites fallen on this stretch We know that conditional on *T* = *τ* , *S* follows a Poisson distribution with parameter *μlλ*(*τ*). Then the joint law of the tree and of the number of mutations is

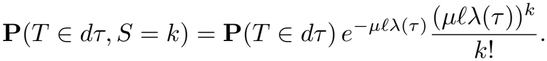

In the limit *l* → 0 (corresponding to a very short genomic stretch), at most one mutation is observed, that is,

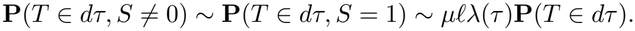

In particular, by integrating over *τ* we obtain:

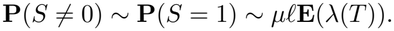

As a consequence, conditioning on the presence of mutation(s) in this small stretch converges to

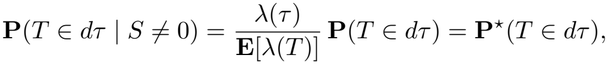

which ends the proof.□

In the absence of recombination, all sites share the same genealogy. Thus, sites along the sequence are not independent: they are linked through a common tree. We now introduce a stochastic model of recombination that allows us to explicitly couple the different trees *T* (*x*) as *x* runs over the sequence.

### 2.4 The Sequentially Markovian Coalescent

Over a short interval of time *dt*, the probability of a recombination event falling on a stretch of span *dℓ* of the alignment is *ρ dt dℓ*. The genomic positions where recombination occurs are called *recombination breakpoints*, and the intervals between consecutive breakpoints are called *non-recombined segments*. All positions within the same non-recombined segment share the same genealogy.

The Sequentially Markovian Coalescent (SMC) is a stochastic model (McVean and Cardin, 2005) that couples the genealogies *T* (*x*) along the sequence. It treats (*T* (*x*); *x* ≥ 0) as a Markov chain indexed by genomic position *x* (a “continuous-time” Markov chain, except that here the index represents genomic position rather than time). The Sequentially Markovian Coalescent actually comes in two flavors: SMC (McVean and Cardin, 2005) and SMC’ (Marjoram and Wall, 2006).

#### Definition 2.2

(SMC and SMC’). *In both SMC and SMC’, the tree chain* (*T* (*x*); *x* ≥ 0) *is piecewise constant along the genome with transition at recombination breakpoints called* **prune-and-regraft transition mechanism**, *described as follows (see Figure 1)*.

**Figure 1:**
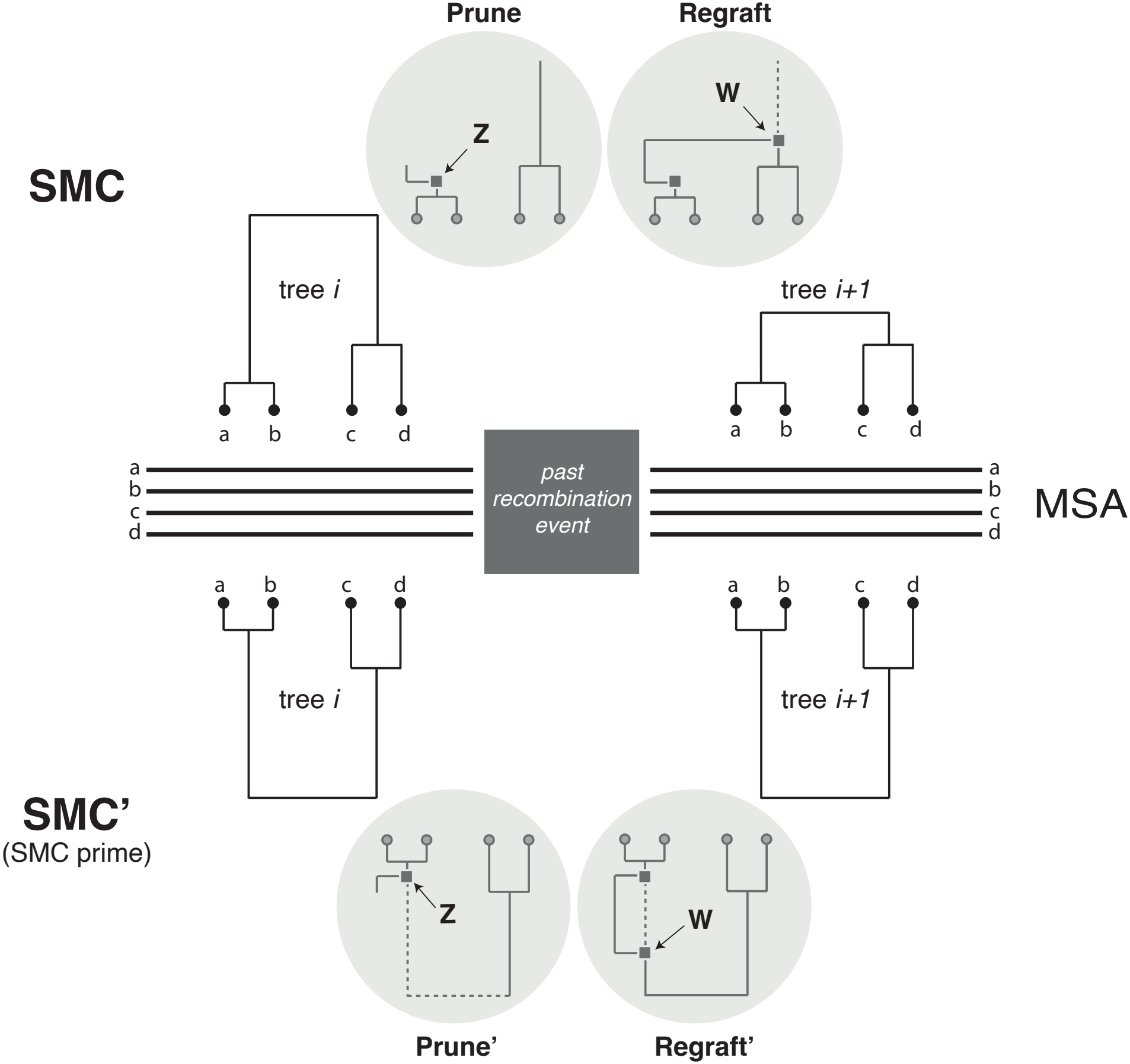
The prune-and-regraft transition mechanism under SMC (top panel) and SMC’ (bottom panel). As in main text, the uniformly picked cutpoint where a lineage is pruned is denoted *Z* and the regrafting point is denoted *W* . The example shown for SMC’ is precisely a hidden recombination event, that leaves the tree unchanged.

- *Start at position x* = 0 *with a tree T*_0_ := *T* (0) *drawn from the standard coalescent distribution* **P**. *The genealogy remains constant, T* (*x*) = *T*_0_, *over the first non-recombined segment* [0, *X*_0_). *Conditional on λ*(*T*_0_) = *ℓ, the segment span X*_0_ *is* independent of *T*_0_ and follows the exponential distribution with parameter *ρℓ*.
- *At position X*_0_, *a recombination occurs and the new tree T*_1_ := *T* (*X*_0_) *is obtained by a transition kernel that we denote p*(*T*_0_, *T*_1_) *under SMC and p*^′^(*T*_0_, *T*_1_) *under SMC’:* **(Prune)** *First, a point Z* = (*s, κ*) *(modeling a punctual recombination event) is picked uniformly in T*_0_, *where s is a time and κ is the label of the lineage passing through Z, and the* **lineage** *κ* **is disconnected at** *Z;* **(Regraft)** *Second, the so-called* **floating lineage** *κ* **is regrafted** *at some point of the subset θ*_*s*+_(*T*_0_) *of T*_0_ *according to standard coalescent rules, where θ*_*s*+_(*T*_0_) *is the set of points of T*_0_ *located at times larger than s and* **(SMC) *excluding*** *the part of lineage κ ancestral to Z;* **(SMC’) *including*** *the part of lineage κ ancestral to Z*.
- *This procedure iterates: subsequent recombination breakpoints occur at positions X*_1_ *< X*_2_ *<* · · ·, *generating trees T*_0_, *T*_1_, *T*_2_, … *along the sequence such that*

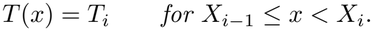

*We call* (*T*_*i*_; *i* ∈ ℕ) **the discrete tree sequence** *and* (*T* (*x*); *x* ≥ 0) *the* **continuous tree sequence**. *Both sequences are Markovian: the discrete sequence has transition probabilities p*(*T, dτ*) *(p*^′^(*T, dτ*) *in the case of SMC’), while the continuous sequence has transition rates ρλ*(*T*) *p*(*T, dτ*) *(ρλ*(*T*) *p*^′^(*T, dτ*) *in the case of SMC’)*.

#### Remark 2.2.

*To be more specific, let us apply the prune-and-regraft transition mechanism to a given tree T* . *Denote by Z the point where the lineage is disconnected and by W the point where it is regrafted. Let i*(*Z*) *be the most recent internal node of T ancestral to Z and let T*^*Z*^ *be the tree T deprived of the segment binding Z and i*(*Z*). *Finally let n*_*t*_(*T*) *denote the number of lineages in T at time t. We apply the same notation to T*^*Z*^. *Note that under SMC, we necessarily have W* ∈ *T*^*Z*^. *Then*

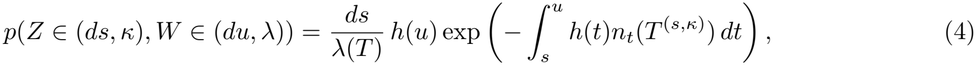

*whereas*

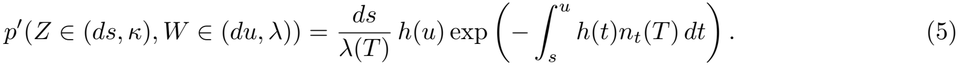

In the case of SMC, two consecutive trees of the discrete sequence are always distinct. In the case of SMC’, two consecutive trees of the discrete sequence can be identical, in case the disconnected lineage is regrafted onto itself (e.g. SMC’ in Figure 1). For any tree *T* , we set

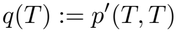

the probability that *T*_1_ = *T* conditional on *T*_0_ = *T* under SMC’.

#### Definition 2.3

(Merged tree sequence). *In the case of SMC’, we define* 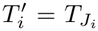 , *and we call* 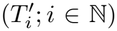 *the* merged tree sequence, *where the increasing sequence* (*J*_*i*_) *is recursively defined by J*_0_ = 0 *and*

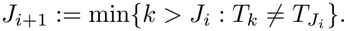

Informally, the merged tree sequence is obtained from the discrete sequence by merging into one segment all consecutive non-recombined segments supporting the same tree (in the strong sense that topology and coalescence times are equal). Algorithms such as *ARGWeaver* (Rasmussen *et al*., 2014) and *msprime* (Kelleher *et al*., 2016) which routinely use SMC’ call “tree sequence” the *merged* tree sequence (Deng *et al*., 2021).

#### Remark 2.3.

*Keep in mind from now on that two consecutive trees T*_*i*_ *and T*_*i*+1_ *of the discrete tree sequence can be identical under SMC’ but are necessarily different under SMC. Under SMC’, two consecutive trees of the* merged *tree sequence, obtained by concatenating all segments supporting the same tree, are by construction different. But it is important to note that T*_*i*_ *will always denote the i-th tree of the* discrete *(not* merged*) tree sequence for both SMC and SMC’*.

## 3 Mathematical properties of the tree sequences

We will call *P, P*^′^ and 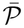 (and their associated expectations ℰ, ℰ^′^ and 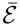) the stationary distribution of the discrete tree sequence under SMC, of the discrete tree sequence under SMC’, and of the merged tree sequence under SMC’, respectively.

### 3.1 The length-biased coalescent is invariant by prune-and-regraft

Our first, fundamental result is that *P* = *P*^′^ = **P**^*⋆*^, that is, **P**^*⋆*^ is the invariant probability of the two discrete tree sequences SMC and SMC’. This result has an elegant proof, which is deferred to the SI, Section 7.1.

#### Remark 3.1.

*An explicit illustration of this invariance is available in the case n* = 2, *where the only important information about the tree is the time to the most recent common ancestor. In that setting, the transition kernel can be written in closed form and one can directly verify that it preserves the length-biased distribution* **P**^*⋆*^ *(see Eq 7 in SI of* Li *and* Durbin, *2011*, *Eq 51 of* Carmi et al., *2014*, *Proposition 3 by* Terhorst, *2026*, *or SI Section 7.3)*.

Recall that the prune-and-regraft transition mechanism of the discrete tree sequence is denoted *p* for SMC and *p*^′^ for SMC’.

#### Proposition 3.2.

*The probability distribution* **P**^*⋆*^ *is invariant by both p and p*^′^, *that is, for any bounded functional F of trees*,

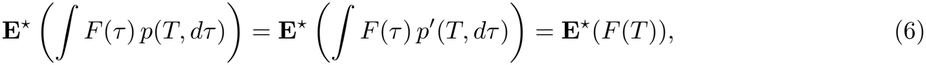

*where it is implicit that the expectation in each term applies to T* . *By uniqueness, the stationary distributions P and P*^′^ *are both equal to* **P**^*⋆*^.

Another way of stating the previous proposition is to say that if *T*_*i*_ has the distribution **P**^*⋆*^, then *T*_*i*+1_ also has. By uniqueness of the stationary distribution, whatever the initial distribution of *T*_0_ or *T*_1_, the distribution of *T*_*i*_ converges to **P**^*⋆*^ as *i* → ∞, both under SMC and under SMC’.

A very important consequence of Proposition 3.2 is that (if *T*_0_ follows **P** then) at any fixed position, the genealogy follows the law **P** of the standard coalescent (possibly time-inhomogeneous), as stated by the following Proposition:

#### Proposition 3.3.

*Under SMC and under SMC’, if T* (0) *follows* **P**, *then T* (*x*) *follows* **P** *at each genomic position x*.

*Proof*. Recalling that the *continuous* tree sequence has transition *rate r*(*T, dτ*) := *ρλ*(*T*)*p*(*T, dτ*) with total mass *m*(*T*) = ∫ *r*(*T, dτ*) = *ρλ*(*T*), we can write its infinitesimal generator *Q* as

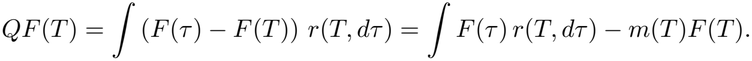

Now we can rewrite Equation (6) as

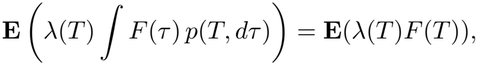

or equivalently as

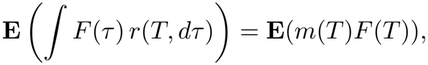

so that

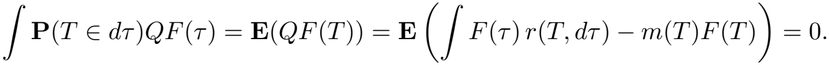

We thus have **P***QF* = 0 for the infinitesimal generator *Q* of the tree sequence holding for any *F* , which means that **P** is invariant for the continuous tree sequence. In other words, if *T* (0) follows **P**, then at every position *x, T* (*x*) follows **P**. The proof in the case of SMC’ is identical.□

#### Remark 3.4.

*Proposition 3*.*3 states that the marginal tree at any given position under both SMC and SMC’ is a standard coalescent tree. This fact has long been accepted based on the following informal argument by* McVean *and* Cardin *(2005):”The backwards-in-time and sequential formulations lead to the same distribution on marginal genealogies because restricting coalescence to lineages that have overlapping ancestral material is equivalent to only allowing the floating lineage to coalesce to the remaining part of the previous genealogy”. In other words, at position x, the floating lineage should in principle (in the coalescent with recombination tracking “backwards in time” all lineages containing genetic material ancestral to the sample) be allowed to coalesce with lineages of T* (*y*) *for y < x. Forbidding coalescences with lineages of T* (*y*) *that are not in T* (*x*) *amounts to “restricting coalescence to lineages that have overlapping ancestral material”. It is not clear why this ‘thinning’ should leave invariant the marginal distribution of the genealogy and a formalization of this argument remains pending. To our knowledge, the first and only successful attempt to rigorously prove the result of Proposition 3*.*3 was done in the case of constant population size (time-homogeneous coalescence rates) by* Zheng et al. *(2014*, *Supp S1), see their Equation (S1*.*1). In passing, they actually prove Equation (S1*.*7), which could be exploited to get the result of Proposition 3*.*2*.

#### Remark 3.5.

*The prune-and-regraft transition mechanism selects a recombination point in the tree and regrafts the floating lineage deeper in time, thus biasing the sequence toward longer trees. This explains why trees with larger length are more likely to be visited by the discrete sequence. This is not true for the continuous sequence because recombination events occur more frequently on longer trees, so that longer trees are supported by shorter segments*.

The discrete tree sequence naturally evolves toward the length-biased distribution **P**^*⋆*^ whereas the marginal distribution of *T* (*x*) is **P** at every position *x*. We must therefore be careful to distinguish the behavior of *T*_*i*_ when *i* is large and that of *T* (*x*) when *x* is large.

### 3.2 Stationary behavior of the tree sequence

Here, we study the behavior of the tree sequence after it has run over a large portion of the genome. We showed previously that under both SMC and SMC’, the discrete tree sequence *T*_*i*_ converges as *i* → ∞ to **P**^*⋆*^ and that the continuous tree sequence *T* (*x*) (is distributed as **P** at any *x* and so) converges as *x* → ∞ to **P**. We now characterize the joint distribution of the tree and of the span of its supporting segment.

#### 3.2.1 Per segment

We define Δ_*i*_ := *X*_*i*_ − *X*_*i*−1_ as the span of the non-recombined segment [*X*_*i*−1_, *X*_*i*_]. The following result stems from Proposition 3.2 and the fact that conditional on *λ*(*T*_*i*_) = *l*, Δ_*i*_ is independent of *T*_*i*_ and exponentially distributed with rate *ρl*.

##### Proposition 3.6.

*The stationary distribution of the pair* (*T*_*i*_, Δ_*i*_) *is given under both SMC and SMC’, by*

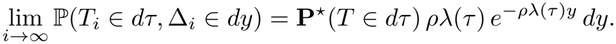

*In particular, integrating this density against the map* (*τ, y*) 1→ *y leads to*

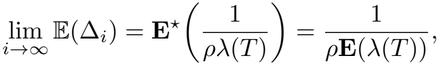

*where the last equality is obtained by taking F* = *λ in* (3).

#### 3.2.2 Per site

Recall from Proposition 3.3 that under both SMC and SMC’, the law of *T* (*x*) is **P** for every *x*, so that the stationary distribution of *T* (*x*) is obviously **P** as *x* → ∞. We let Δ(*x*) be the span of the non-recombined segment straddling *x*, so that Δ(*x*) = Δ_*i*_ for the *i* such that *T* (*x*) = *T*_*i*_.

##### Proposition 3.7.

*The stationary distribution of* (Δ(*x*), *T* (*x*)) *is given, under both SMC and SMC’, by*

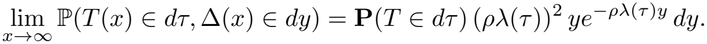

*In particular, integrating this density against the map* (*τ, y*) 1→ *y leads to*

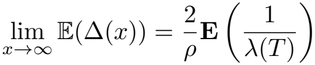

*Proof*. We already know that *T* (*x*) has distribution **P**. Let *G*(*x*) and *D*(*x*) denote respectively the left and right endpoints of the non-recombined segment containing *x*. Conditional on *T* (*x*) = *τ* , the Renewal Theorem (Karlin and Taylor, 1975, Theorem 4.2) ensures that as *x* → ∞ the random variables *x*−*G*(*x*) and *D*(*x*)−*x* are independent exponential random variables with common parameter *ρλ*(*τ*). Now the conditional density of Δ(*x*) = *D*(*x*) − *G*(*x*) = (*D*(*x*) − *x*) + (*x* − *G*(*x*)) is readily obtained by convoluting the two exponential densities.

Propositions 3.6 and 3.7 show that:

- In the discrete tree sequence, segment spans are exponentially distributed, while trees follow the length-biased distribution **P**^*⋆*^: sampling a segment induces a bias toward longer trees, but has obviously no effect on the segment span distribution;
- In the continuous tree sequence, the tree has distribution **P**, while segments are span-biased. Sampling a position along the genome biases by segment span, but has no effect on the tree distribution.

An alternative proof of the relationship between the two stationary distributions is given in SI, Section 7.2.

### 3.3 Diversity in a non-recombined segment

Here, we study the numbers of mutations harbored in distinct non-recombined segments. We know that the segments supporting deep trees are short but densely covered with SNPs, and that the segments supporting shallow trees are long but sparsely covered with SNPs.

Let *S*_*i*_ be the number of mutations falling in the *i*-th non-recombined segment (*X*_*i*−1_, *X*_*i*_) of the discrete tree sequence, with span Δ_*i*_ = *X*_*i*_ − *X*_*i*−1_ and unique associated tree *T*_*i*_.

The next statement holds for both SMC and SMC’ provided that *S*_*i*_ is defined as the number of polymorphic sites in the *i*-th tree of the *discrete* (not merged) tree sequence for both (see Remark 2.3).

#### Proposition 3.8.

*The numbers* (*S*_*i*_) *of polymorphic sites in each non-recombined segment are independent and identically distributed random variables. More specifically, for each i, S*_*i*_ *is independent of T*_*i*_ *and geometric with success probability ρ/*(*μ* + *ρ*), *that is*

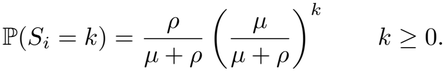

*In particular*, E(*S*_*i*_) = *μ/ρ*.

#### Remark 3.9.

*We knew that the density of SNPs is large in short segments and low in long segments. Actually, Proposition 3*.*8 states that the compensation is exact, so that the numbers of mutations harbored in non-recombined segments all have the same expectation and even the same distribution*.

*Proof*. Conditional on *T*_*i*_, the span Δ_*i*_ of the non-recombined segment is exponential with parameter *ρλ*(*T*_*i*_). As a consequence, *λ*(*T*_*i*_)Δ_*i*_ is independent of *T*_*i*_ and exponential with parameter *ρ*. Now conditional on (*T*_*i*_, Δ_*i*_), *S*_*i*_ is a Poisson random variable with parameter *μλ*(*T*_*i*_)Δ_*i*_. This shows that *S*_*i*_ is independent of *T*_*i*_ and that its probability generating function *φ* is given for any *u* ∈ [0, 1] by

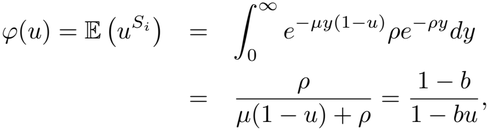

where *b* = *μ/*(*μ* + *ρ*). This shows that *S*_*i*_ is geometric with success probability 1 − *b*.□

#### Remark 3.10.

*A nice interpretation is that of a race between recombination and mutation. Conditional on λ*(*T*_*i*_) = *l, mutation events occur as a Poisson point process with intensity μl and recombination events occur as a Poisson point process with intensity ρl. Thanks to well-known properties of Poisson point processes, the union of these two point processes is a Poisson point process with intensity μl* + *ρl and the identities of points (mutation or recombination) are independent, mutation with probability μl/*(*μl* + *ρl*) = *b or recombination with probability ρl/*(*μl* + *ρl*) = 1 − *b. The number of mutations in the segment is the number of points with ‘mutation’ identity, fallen before the first point with ‘recombination’ identity, which indeed is geometric with success probability* 1 − *b*.

### 3.4 Specific properties of the merged tree sequence (SMC’)

Here we compute *q*(*T*) = *p*^′^(*T, T*), which is the probability under SMC’ that *T*_*i*+1_ = *T* conditional on *T*_*i*_ = *T* .

#### Proposition 3.11.

*For any edge e in T* , *let l*(*e*) *denote its lower end (node closer to tips) and u*(*e*) *its upper end (node closer to root). Then*

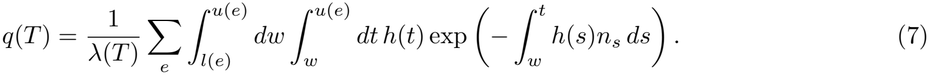

*When n* = 2, *T has length λ*(*T*) = 2*A*(*T*) , *where A*(*T*) *is the time to MRCA of T and*

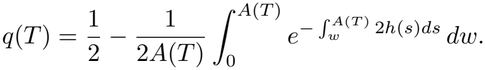

*If we assume further that h* ≡ 1 *(constant demography), we get*

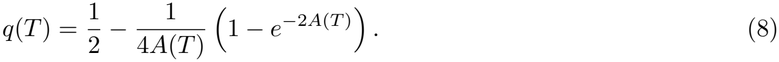

#### Remark 3.12.

*Equation* (7) *can also be found by integrating Eq (57) of* Carmi et al. *(2014) over s, and in some alternative form in Theorems 1 and 2 of* Deng et al. *(2021) in the case h* ≡ 1 *(constant population size), where α*(*T*) *denotes* 1 − *q*(*T*) *in our notation. In the case n* = 2, *Equation* (8) *appeared on various occasions, including in Appendix 4 of* Wiuf *and* Hein *(1999b)*, *as Eq (8) in* Eriksson et al. *(2009) and as Eq (2) in* Terhorst *(2026) for n* = 2, *where our q is denoted p*_*sil*_.

*Proof*. If the disconnected point *w* belongs to the edge *e*, the probability of regrafting on *e* is

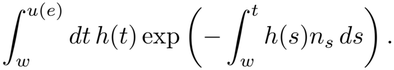

Integrating over *w* yields Equation (7).

In the case where *n* = 2, we have two identical edges with length *A*(*T*) = *a*, so that

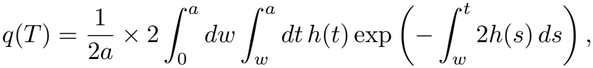

that can be integrated as

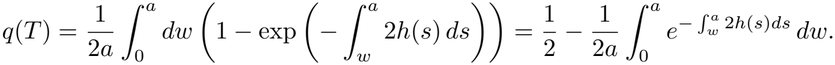

When *h* ≡ 1, we easily compute

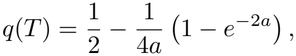

which ends the proof.

#### Remark 3.13.

*Under SMC’, the merged tree sequence is obtained from the discrete tree sequence by merging consecutive occurrences of the same tree. Conversely, the discrete tree sequence can be obtained from the merged tree sequence by repeating each of its occurrences of any given tree T a number of times which is geometrically distributed with failure q*(*T*).

*Similarly, if in addition to the merged tree sequence, one is given the associated segments of constancy of the continuous tree sequence, one can obtain the positions of the silent cutpoints by throwing in each segment supporting a tree T a Poisson point process with intensity ρλ*(*T*)*q*(*T*).

Next we define 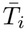 as the *i*-th tree of the merged tree sequence, defined as 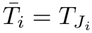 , where the increasing sequence (*J*_*i*_) is recursively defined by *J*_0_ = 0 and

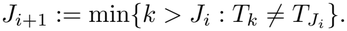

Similarly, we can define the span 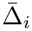 of the *i*-th interval of constancy of the merged tree sequence as

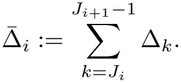

We are now interested in the stationary distribution 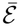 of the bivariate Markov chain 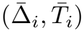 similarly as in Proposition 3.6.

#### Proposition 3.14.

*The stationary distribution of the pair* 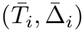 *is given by*

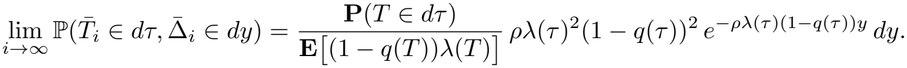

*In particular*,

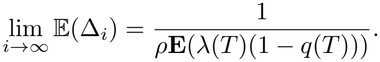

*Proof*. Let *F* be any bounded measurable functional *F* of trees. Recall that ℰ^′^ stands for the stationary distribution of the discrete tree sequence under SMC’. Then by the Ergodic Theorem,

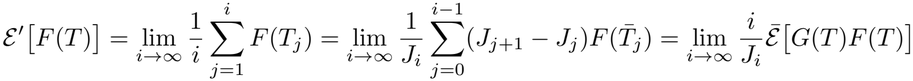

where conditional on *T* , *G*(*T*) is a shifted geometric r.v. with success probability 1 − *q*(*T*) and so with expectation 1*/*(1 − *q*(*T*)). Similarly, *J*_*i*_*/i* converges a.s. to the constant 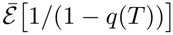 so that

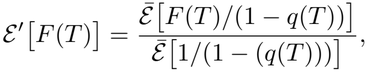

or equivalently

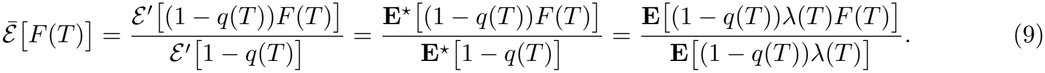

This shows that

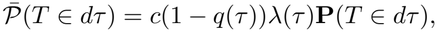

With

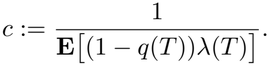

Now asymptotically as *i* → ∞, conditional on 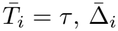 has the law of 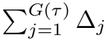, where *G*(*τ*) is geometric with success probability 1 − *q*(*τ*) and the Δ_*j*_’s are independent and exponentially distributed with parameter *ρλ*(*τ*), that is, the exponential law with parameter *ρλ*(*τ*)(1 − *q*(*τ*)). As a consequence,

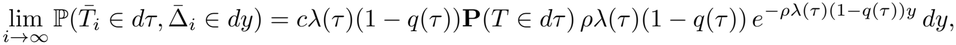

which is the announced result.

## 4 Genome-wide averages

We already said that *T*_0_ has law **P**. However, (*T*_*i*_) converges in distribution to **P**^*⋆*^. As a consequence, computing statistics for the *i*-th tree *T*_*i*_, where *i* is large, yields a statistic for a tree with law **P**^*⋆*^. Similarly, computing statistics for the *i*-th pair (*T*_*i*_, *T*_*i*+1_) yields a statistic for trees with the same law as (*T*_*k*_, *T*_*k*+1_), where *T*_*k*_ has law **P**^*⋆*^. By the ergodic theorem for Markov chains, averaging over the *i* first trees 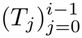 or pairs (*T*_*j*_, *T*_*j*+1_) will similarly yield a statistic with law **P**^*⋆*^, unless each *T*_*j*_ is weighted by the span Δ_*j*_ of its interval of constancy, or equivalently by 1*/λ*(*T*_*j*_), in which case the law is **P** (see Section 4.4 for an extensive summary).

### 4.1 Definition: Bipartitions

A polymorphic (or segregating) site is any position in the multiple sequence alignment where not all *n* sequences carry the same nucleotide. At such a site, the mutation naturally splits the sample into two groups: the sequences that carry the derived (mutant) allele and those that carry the ancestral allele. We call this split a bipartition.

We enumerate segregating sites in the order they appear on the sequence and we let *B*_*j*_ ⊂ {1, … , *n*} denote the subset of sequences that carry the derived allele at the *j*-th segregating site. The remaining sequences 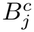 carry the ancestral allele. The pair (*B*_*j*_, 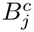) is called the bipartition at segregating site *j*.

Many classical population-genetic statistics are simply “rules” (mathematically, maps *f* : *P*({1, … , *n*}) → [0, ∞)) that assign a number to each bipartition. Let us give a few useful examples.

#### Allele frequency

The simplest statistic is the frequency of the derived allele:

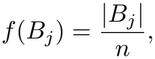

where |*B*_*j*_| denotes the cardinality of *B*_*j*_. This is just the fraction of sequences in the sample that carry the mutant allele at site *j*.

#### Site Frequency Spectrum

To ask whether mutation *j* is carried by exactly *m* sequences, we use

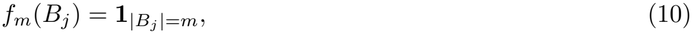

which equals 1 if |*B*_*j*_| = *m* and 0 otherwise. Averaging these indicators across all polymorphic sites counts the proportion of mutations that appear exactly in *m* sequences. Collecting these counts for *m* = 1, … , *n* − 1 yields the *site frequency spectrum* (SFS) of the alignment.

#### Pairwise differences and nucleotide diversity

Consider two particular sequences *k* and *l*. They differ at site *j* exactly when one carries the derived allele and the other does not. This event is captured by

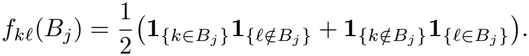

If we sum over all unordered pairs of sequences, we obtain the total number of pairwise differences at site *j*:

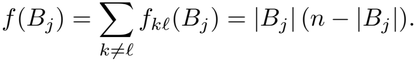

The genome-wide average of *f* (*B*_*j*_) across all segregating sites is the average number of pairwise differences, also called nucleotide diversity and denoted *π*.

#### Linkage disequilibrium

It is also useful to compare two different polymorphic sites. A statistic on *pairs* of bipartitions, *g* : *P*({1, … , *n*})^2^ → [0, ∞), allows us to measure associations. For example,

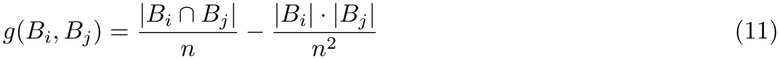

is the linkage disequilibrium *D*_*ij*_ between sites *i* and *j*. The first term is the observed proportion of sequences carrying both derived alleles; the second is the product of the two individual allele frequencies. This statistic quantifies whether the two mutations occur on the same haplotypes more often than expected by chance.

### 4.2 Univariate genome-wide averages

In this section, we provide mathematical predictions for the quantities estimated by genome-wide averages across segregating sites, using the formalism introduced in the previous section. These predictions derive from an application of the Ergodic Theorem to the Sequentially Markovian Coalescent.

#### Notation 4.1.

*From now on we define S*_*n*_(*L*) *as the total number of segregating sites on the stretch* (0, *L*) *and R*_*n*_(*L*) *as the total number of non-recombined segments on* (0, *L*).

In the following sections, we let *L* → ∞.

#### 4.2.1 A general result

The following statement is a general result on genome-wide averages over segregating sites and is proved in SI, Section 7.4. Let *f* be any real function that takes as an argument a bipartition, as those introduced in Section 4.1.

##### Proposition 4.2.

*We have*

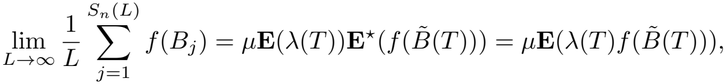

*where* 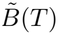 *is the (random) set of carriers of a mutation uniformly distributed in T* , *and the last equality is obtained by taking* 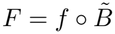 *in* (3). *Taking f* = 1, *we get the overall density of mutations*

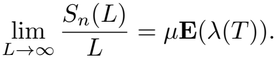

*Analogously, the overall density of recombination events is given by*

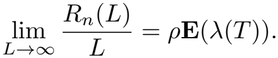

*In particular*,

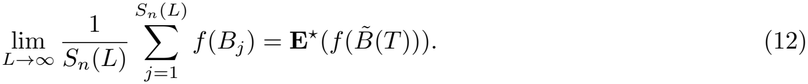

Equation (12) formalizes the idea that genome-wide averages can be computed from a single random tree and a single uniform mutation, provided the tree is sampled according to **P**^*⋆*^. It can be applied to various functions *f* , as those introduced in Section 4.1. This is the goal of the next section.

#### 4.2.2 Application to genome-wide SFS and average frequency

Under the neutral model, the theoretical distribution of allele frequencies and the SFS were derived in several seminal studies, both independently of the coalescent framework (Ewens, 1972; Watterson, 1975) and within it (Fu, 1995). More specifically, Fu (1995) established general expressions linking the expected SFS to the lengths of edges in the Kingman coalescent genealogy. Under the standard neutral model with constant population size, the expected SFS follows a 1*/i* relationship, where *i* denotes the derived allele count. Extensions of the coalescent to populations with variable size further showed how changes in population size modify the distribution of coalescence times and, consequently, the expected SFS.

The SFS was initially used to develop neutrality tests designed to detect departures from the neutral model (Tajima, 1989; Fu and Li, 1993; Achaz, 2009). It was subsequently widely adopted for demographic inference, with methods such as *dadi*, which uses a diffusion approximation to the Wright–Fisher process (Gutenkunst *et al*., 2009) or *Stairway Plot* (Liu and Fu, 2015).

##### Notation 4.3.

*For any tree T* , *we will denote by A*(*T*) *the time to MRCA of T* . *For any tree T and integer m, we will denote by σ*_*m*_(*T*) *the set of points of T subtending m tips*.

Recall that *f*_*m*_(*B*) = **1**_|*B*|=*m*_, so that the genome-wide average of *f*_*m*_ yields the size of bin *m* in the SFS.

##### Corollary 4.4.

*The size of bin m in the genome-wide SFS is given by*

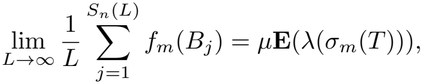

*where σ*_*m*_(*T*) *is the set of points of T subtending m tips. The size of bin m in the normalized SFS is given by*

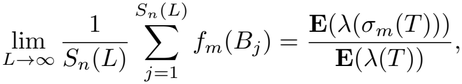

*As a consequence, the average frequency of mutations over the sequence is given by*

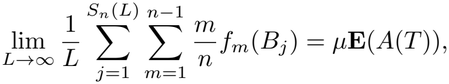

*and the average frequency per segregating site is*

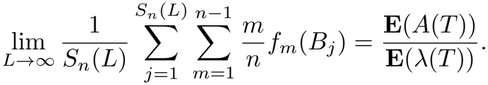

The first two equalities confirm that up to some multiplicative constant, the size of bin *m* in the genome-wide SFS is equal to the expected total edge length subtending *m* tips in the standard coalescent (no length bias). Actually, this is the probability, in the length-biased coalescent, that the number of tips carrying a uniform mutation is equal to *m*. See proof and Section 4.4. The last two equalities show that up to some multiplicative constant, the genome-wide average mutation frequency is equal to the expected time to mrca in the standard coalescent.

### 4.3 Bivariate genome-wide averages

There are several possible extensions of Proposition 4.2 to functionals of two-site bipartitions. Here we will only consider extensions corresponding to pairs of mutations that belong to the same non-recombined segment, but see SI, Section 7.5, for pairs of mutations belonging to adjacent non-recombined segments. The following statement is a general result on genome-wide averages over pairs of same-segment segregating sites, and is proved in SI, Section 7.5.

#### 4.3.1 A general result

For any pair *i < j* of mutations, we write *i* ∼ *j* if *i* and *j* belong to the same recombining segment.

##### Proposition 4.5.

*Recall S*_*n*_(*L*) *is the total number of segregating sites on the stretch* (0, *L*). *Then*

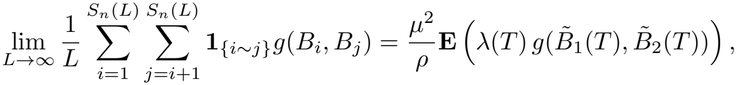

*where* 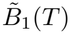 *and* 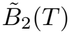 *are the (random) sets of carriers of two independent mutations uniformly distributed in the same (random) tree T* .

Taking *g* as in (11) in the previous statement yields the genome-wide average of linkage-disequilibrium within non-recombined segments, denoted as *D*_0_ in Kerdoncuff *et al*. (2023). In the next section, we will be a little more specific by studying the double mutant frequency spectrum (DMFS), that is, the number of double mutants present at frequency *m* on the same segment.

#### 4.3.2 The frequency spectrum of double mutants per non-recombined segment

The two-site frequency spectrum (2-SFS) was introduced as an extension of the site frequency spectrum, accounting for pairs of sites, which captures the joint distribution of allele frequencies at pairs of sites and therefore contains information about linkage and recombination (Golding, 1984; Hudson, 1985; Ethier and Griffiths, 1990). Such two-site statistics have been used to estimate fine-scale recombination maps and to infer changes in effective population size through time (McVean *et al*., 2004; Ragsdale and Gutenkunst, 2017). Ferretti *et al*. (2018) further characterized the nested and disjoint components of the 2-SFS, as defined by Hobolth and Wiuf (2009), for completely linked sites in the absence of recombination using a coalescent approach. The double-mutant frequency spectrum, defined hereafter, can be computed from the nested component of the 2-SFS per non-recombined segment by summing entries that are symmetric with respect to the diagonal.

Define

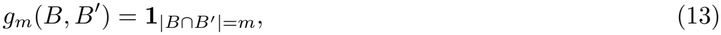

so that the genome-wide average of *g*_*m*_ over pairs of mutations located on the same non-recombined segment yields the size of bin *m* in the **frequency spectrum of double mutants** (DMFS).

##### Corollary 4.6.

*The size of bin m in the genome-wide DMFS is given by*

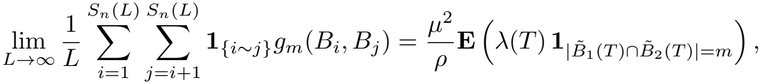

*and*

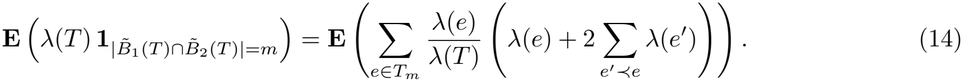

*where T*_*m*_ *denotes the set of edges subtending m tips and e*^′^ ≺ *e means that edge e*^′^ *is ancestral to edge e (and different from edge e). As a consequence, the genome-wide average frequency of double mutants between pairs of site per non-recombined segment over the sequence is given by*

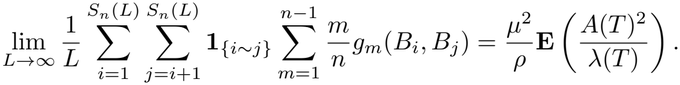

*Note that the average frequency of double mutants per non-recombined segment is given by*

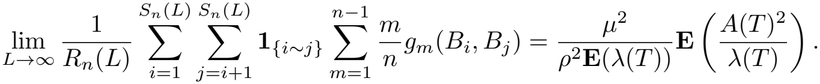

The first equality shows that the size of bin *m* in the genome-wide double mutant SFS is equal, up to some multiplicative constant, to the probability, in the length-biased coalescent, that the number of tips carrying two independent uniform mutations is equal to *m* (see proof). The second equality proposes a way of computing this probability. See also Section 4.4. The last two equalities show that up to some multiplicative constant, the genome-wide average double mutant frequency is equal to the expectation, in the length-biased coalescent, of the squared ratio of time to mrca to total length.

### 4.4 Beyond P and P^*⋆*^: Genome-wide frequency spectrum of single or double mutants

Here, we want to relate in a single framework all possible ways of computing an expected Site Frequency Spectrum (SFS or DMFS).

To fix ideas and wipe up any confusion stemming from the diversity of possible theoretical ways available to compute an expected frequency spectrum (unbiased or length-biased tree distribution, random mutations or edge lengths), we emphasize that whichever the method, it should give rise to the same result: the frequency spectrum one would obtain by counting mutations if the sequence were infinitely long.

One simple, comprehensive way of expressing such genome-wide averages is by counting mutations on each non-recombined segment and average over segments, as follows:

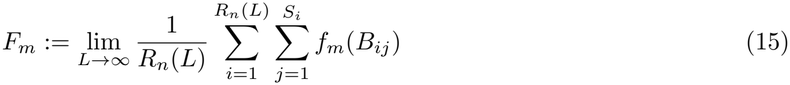

and

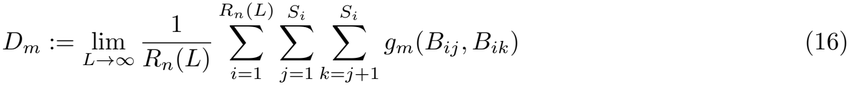

where *S*_*i*_ is the number of segregating sites, and *B*_*ij*_ the *j*-th bipartition in the *i*-th non-recombined segment.

#### Proposition 4.7.

*When f*_*m*_ *is defined as in* (10) *and g*_*m*_ *is defined as in* (13), *F*_*m*_ *is the genome-wide, per segment average, number of mutations carried by m individuals and D*_*m*_ *is the genome-wide, per segment average, number of pairs of mutations carried by m individuals. Then we get*

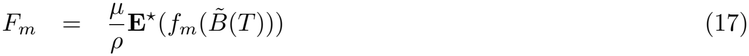

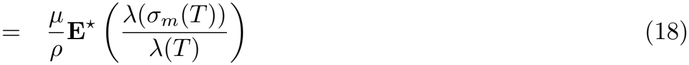

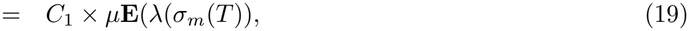

*where*

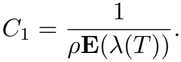

*Similarly*,

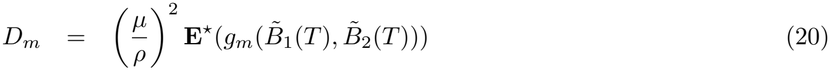

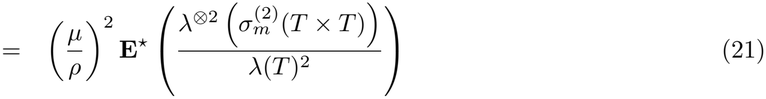

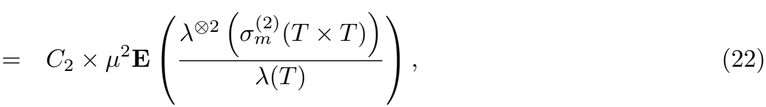

*where λ*^⊗2^ *is a measure of area (standard product of length measures)*, 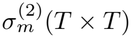 *is the set of pairs* (*x, y*) *such that y is a descendant of x and subtending m tips, and*

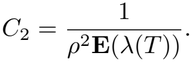

*Recall that an explicit way of computing D*_*m*_ *is given by Eq* (14).

*Proof*. Applying ergodicity as stated in Proposition 4.2 or Corollary 4.4, leads to (17). Averaging over the position of the uniform mutation yields (18) and applying the definition of **P**^*⋆*^ yields (19).

Similarly, applying ergodicity as stated in Proposition 4.5 or Corollary 4.6, leads to (20). Averaging over the position of the uniform mutation yields (21) and applying the definition of **P**^*⋆*^ yields (22).□

#### Remark 4.8.

*Of course, normalizing by S*_*n*_(*L*), *or by L, instead of R*_*n*_(*L*) *in* (15), *resp*. (16), *would merely replace C*_1_, *resp. C*_2_, *with another multiplying factor (check Proposition 4*.*2)*. *As a conclusion, up to some multiplicative constant, F*_*m*_ *and D*_*m*_ *can be obtained by simulating a large number of independent, unbiased coalescent trees and taking the average of the following statistic:*

- *For F*_*m*_, *list all edges subtending m tips; for each edge, record its length and sum;*
- *For D*_*m*_, *list all edges subtending m tips; for each edge, record its length multiplied by the fraction of tree length above it (including it), and sum*.

It is interesting to note that these quantities can also be obtained from the discrete tree sequence as follows. Using only edge lengths of each tree in the discrete tree sequence, we can compute

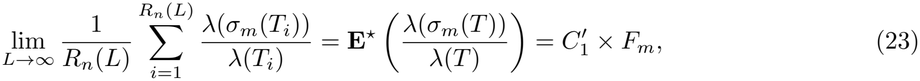

with 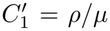, because *P*^*⋆*^ is the stationary probability of the discrete tree sequence. Using edge lengths along with spans of non-recombined segments, we can compute

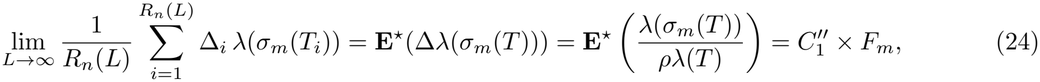

with 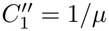. Similarly, using only edge lengths, we can compute

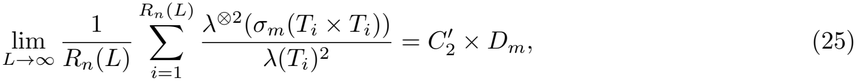

with 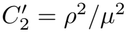, and using segment spans in addition to edge lengths, we can compute

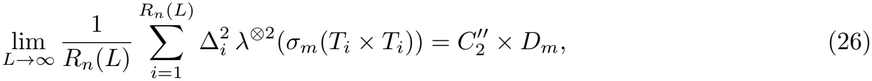

with 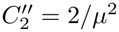.

## 5 Applications

### 5.1 Monte-Carlo simulations

#### General framework

To simulate the different statistics discussed in this paper under **P** and **P**^*⋆*^, we used *msprime* (Kelleher *et al*., 2016) to simulate 10 independent tree sequences of two sample sizes (*n* = 2 and *n* = 10), under both SMC and SMC’. For each of these four simulation settings, we considered a sequence of *L* = 10^8^ span units, a mutation rate value of *μ* = 10^−3^ per unit of time and per unit of sequence span, and a recombination rate value of *ρ* = 10^−4^ per unit of time and per unit of sequence span, resulting in an average number of *ρL***E** [*λ*(*T*)] = 2 × 10^4^ distinct trees per sequence for *n* = 2 and approximately 5.7 × 10^4^ distinct trees for *n* = 10 under SMC. A ratio *μ/ρ* = 10 provides a sufficient number of polymorphic sites (*μ/ρ* =10 polymorphic sites per segment in expectation) and of pairs of polymorphic sites ((*μ/ρ*)^2^ = 100 unordered pairs per segment in expectation) to illustrate the results presented in Section 4.1. Except where specified otherwise, we considered a constant effective population size, such that 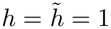.

Each set of statistics was additionally estimated from 10,000 independent trees generated under the Kingman coalescent model and adequately weighted.

#### Simulations of distributions

Here we illustrate, thanks to the time to the most recent common ancestor (TMRCA), both the unbiased distribution (**P**) and the length-biased distribution (**P**^*⋆*^), using the sampling schemes shown in Figure 2. First, the unbiased distribution (**P**), which is that of the standard Kingman coalescent, is estimated either from unweighted independent Kingman trees or by sampling genealogies according to their genomic segments and subsequently weighting them by their span. Second, the length-biased distribution (**P**^*⋆*^) is simulated either by sampling independent Kingman trees weighted by their total length or by sampling genealogies from the discrete tree sequence, assigning a weight of 1 to each segment. When an analytical expression is available for the desired density, we use it instead of Monte-Carlo simulation of independent trees. This is the case for the TMRCA density under **P**, which follows an exponential distribution for a sample size of *n* = 2 and a hypoexponential distribution for a sample size of *n* = 10 (Ross, 2014).

**Figure 2:**
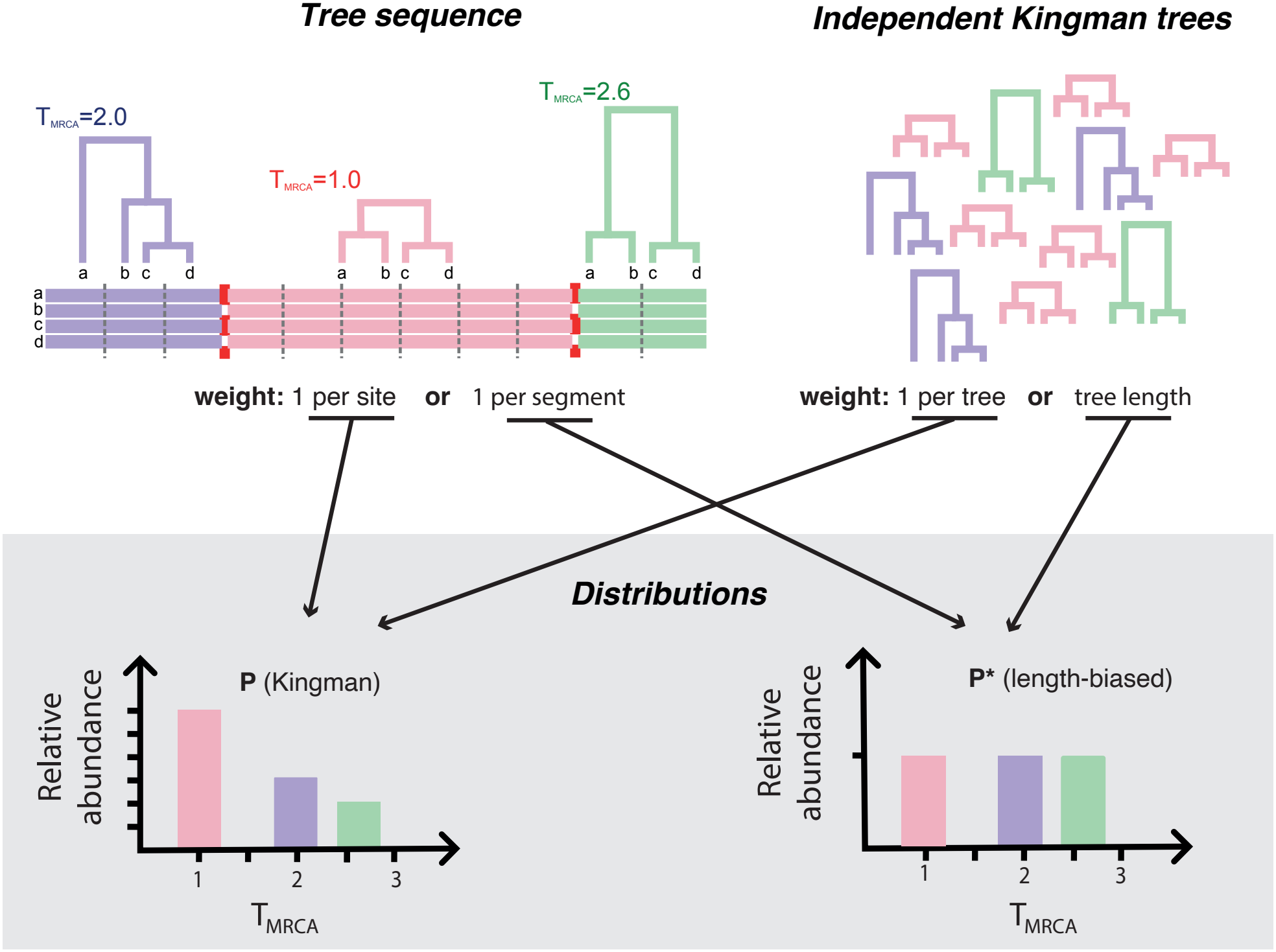
Schematic illustrating the difference between **P** and **P**^*⋆*^ (exemplified with the time to MRCA but applicable to any other marginal) and the procedures used to generate them. The top left panel shows a tree sequence and the two distributions that can be derived from it: a per-segment distribution and a per-site distribution. The top right panel shows that these two distributions can be obtained from independent Kingman coalescent trees by giving them different weights.

We also estimated the expected site frequency spectrum (SFS) and the expected double-mutant frequency spectrum (DMFS) per non-recombined segment from independent Kingman trees as follows. For the SFS, we summed the edge lengths associated with each derived allele frequency class. To estimate the DMFS, we used Equation 14 by dividing the DMFS, expressed as edge area, by the total edge length of each independently sampled genealogy over which the measure is averaged. These estimates were compared with the corresponding spectra observed genome-wide in the simulated tree sequences, expressed as the number of sites and the number of pairs of sites, respectively. Note that, as for the TMRCA, both spectra could alternatively be computed from simulated discrete or merged tree sequence by summing the edge lengths (or edge areas, for the DMFS) across sampled genealogies and weighting each contribution by its genomic span.

#### From the merged to the discrete tree sequence

Under SMC’, hidden recombination events can occur without modifying the genealogy from one segment of the discrete tree sequence to the other. Such events are therefore undetectable by methods used to infer ARGs even when the ratio *μ/ρ* ≫ 1, and they are not recorded by *msprime*, which only outputs the merged tree sequence. To estimate the TMRCA distribution under the discrete tree sequence from the merged tree sequence, we used the merged tree sequences simulated under SMC’ and we calculated, for each merged segment, the per-site probability of a hidden recombination event, conditional on the marginal tree *T*_*i*_. Following Equation 7 and Remark 3.13, we sampled the number of hidden recombination events in the *i*-th merged segment from a Poisson distribution with parameter *ρq*(*T*)*λ*(*T*)Δ_*i*_, where Δ_*i*_ is its segment span. Finally, we estimated the TMRCA distribution under the discrete tree sequence by weighting each occurrence by a value of 1 plus the sampled number of hidden events.

### 5.2 Genome-wide measures of TMRCA

Under the standard neutral model the distribution of the TMRCA is given by the convolution of the exponential distributions of the successive sojourn times between coalescent events, whose dependence on sample size was characterized by Kingman (Kingman, 1982b,a; Wakeley, 2009). In particular, the pairwise TMRCA, often denoted *T*_2_, is the time to the most recent common ancestor of a pair of sampled lineages and has been widely used to infer inverse instantaneous coalescence rate (IICR) curves (Mazet *et al*., 2016), notably through methods such as PSMC (Li and Durbin, 2011).

#### Comparing P and P^*⋆*^

First, we compare the TMRCA distributions obtained using the four sampling schemes (Figure 3). The genome-wide distribution, for both *n* = 2 and *n* = 10, under **P**^*⋆*^ is shifted towards older TMRCA values compared with **P**. This difference illustrates the effect of length bias on the distribution of genealogical statistics: trees with older TMRCA tend to be larger and are therefore overrepresented in the discrete tree sequence relative to the Kingman distribution. However, these trees tend to persist over shorter genomic intervals, so they are underrepresented when sampling according to genomic positions.

**Figure 3:**
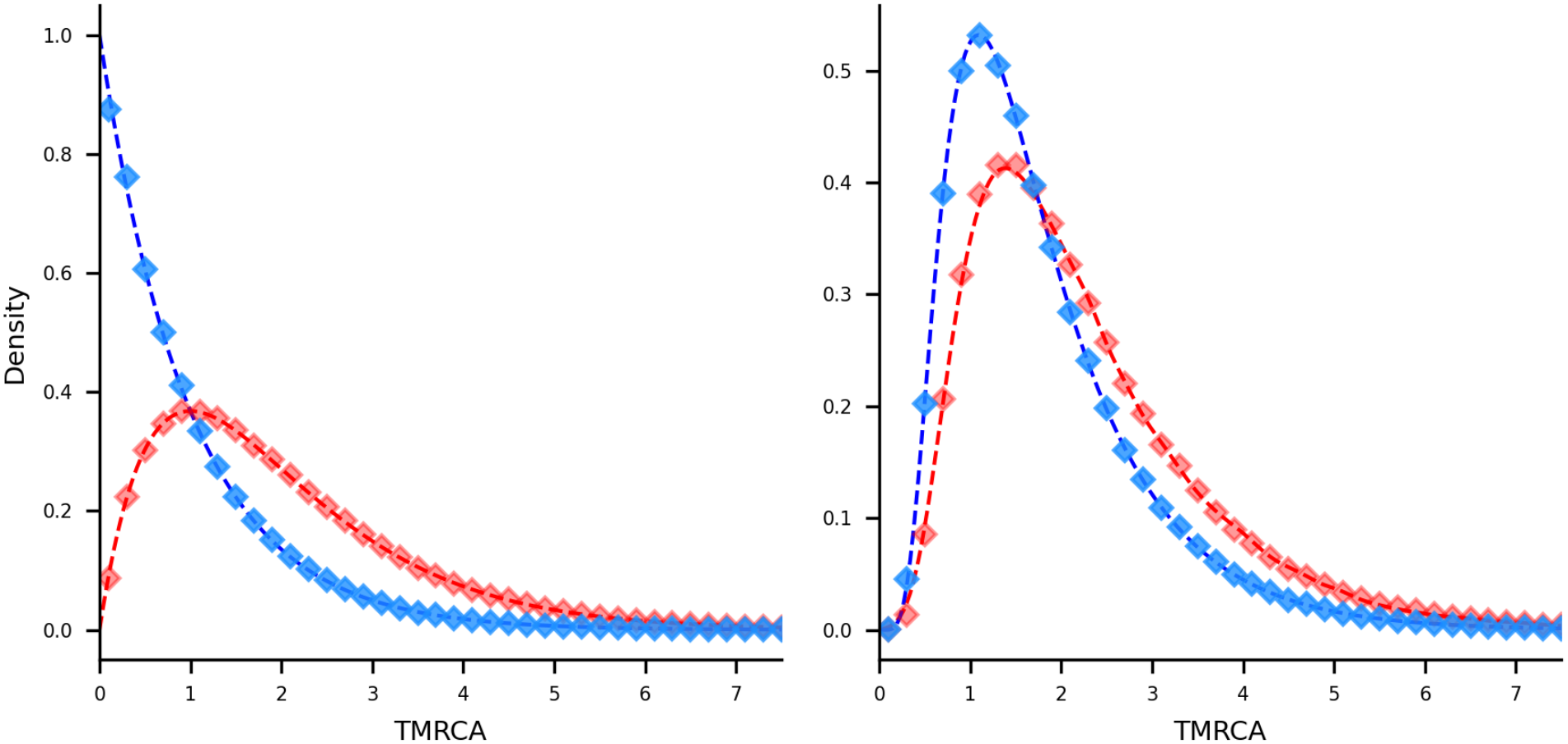
TMRCA distributions for *n* = 2 (left panel) and *n* = 10 (right panel) under a constant effective population size scenario. The density of TMRCA under **P** is shown in blue, and under **P**^*⋆*^ in red. Diamonds represent the distributions observed from tree sequences simulated under the SMC with *msprime*, while dashed lines represent the corresponding expected densities from independent trees (see main text).

#### Comparing the discrete and the merged tree sequence (SMC’)

Figure 4 compares the TMRCA distributions of **P**^*⋆*^ obtained from the discrete and merged tree sequences under SMC’, together with their corresponding simulated densities from independent trees.

**Figure 4:**
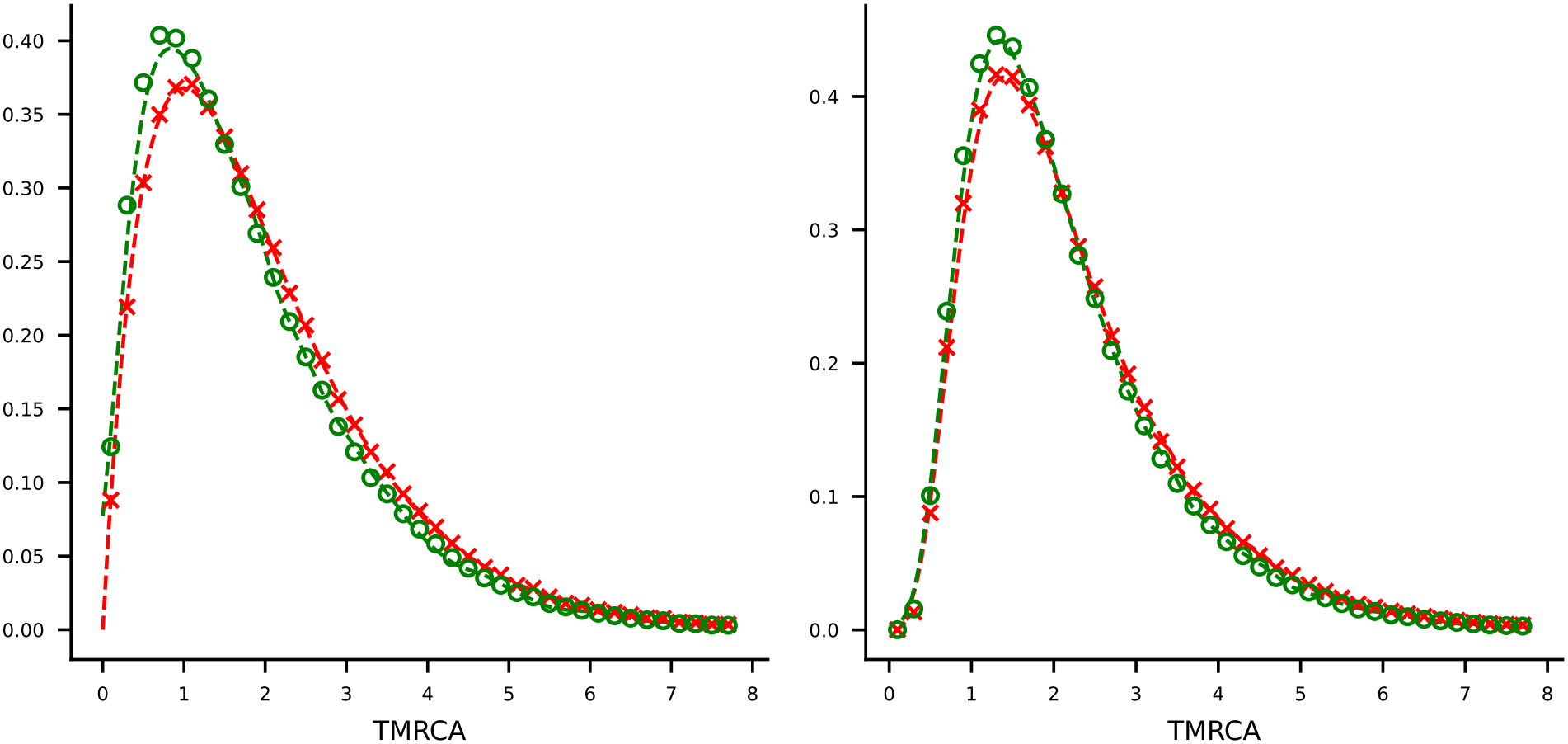
TMRCA distributions under **P**^*^ for *n* = 2 (left panel) and *n* = 10 (right panel) under a constant effective population size scenario. The TMRCA distribution of the merged tree sequence, resp. of the discrete tree sequence, is shown in green, resp. in red. The red crosses and the green circles represent the distributions computed from either the merged or discrete tree sequences simulated under the SMC’ model with *msprime*, while the green and red dashed lines represent the expected densities.

The distribution obtained from the merged tree sequence remains biased towards longer trees compared with the Kingman distribution (compare Figure 3), but this bias is less pronounced than in the discrete tree sequence. This can be explained by the fact that trees with long edges are more prone to produce hidden recombination events. The merged blocks therefore reduce the number of long trees along the merged tree sequence compared to the discrete tree sequence.

### 5.3 Genome-wide frequency spectrum

In Figure 5, the spectra are reported as counts of polymorphic sites (for the SFS) or as counts of pairs of sites per segment at the genome-wide scale (for the DMFS). As expected, the observed genome-wide SFS, both computed from the discrete tree sequence and from independent trees, follows the 1*/i* expectation of the Kingman coalescent. In contrast and according to equation 14, the DMFS per non-recombined segments displays a deviation from the expectations under the Kingman coalescent. To match the discrete tree sequence estimate, a weight of 1*/λ*(*T*) was apply to the independent tree simulations as explain in previous section (Figure 5).

**Figure 5:**
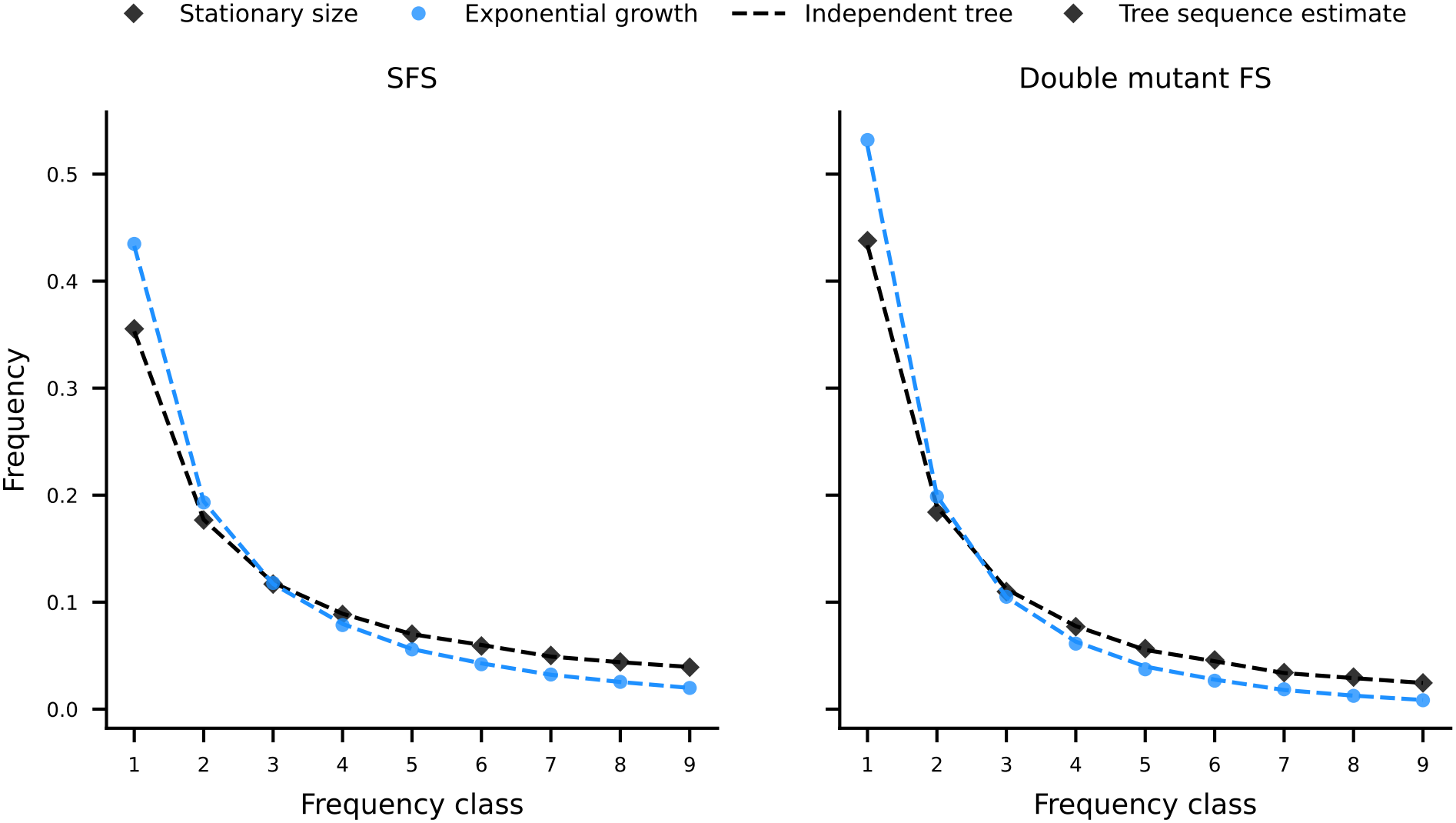
Estimates of the expected frequency spectrum of single mutants (SFS) and double mutants per non-recombined segment (DMFS), shown in the left and right panels, respectively, for two demographic scenarios, constant demography and exponential growth. Dots correspond to genome-wide averages obtained from simulations of the tree sequence, and dashed lines to Monte Carlo averages from independent trees using theoretical formula (19) for the left panel and (22) for the right panel.

Finally, we investigated the behavior of these estimates under non-equilibrium demography, considering a scenario of exponential population expansion, with an initial population size of *N*_0_ = 1*/*4 at time *t* = 1 and a growth rate of 1.38. Figure 5 shows that the estimation remains robust in this setting, as applying the same formula to independently simulated trees yields an estimate close to the observed number of pairs per block along the tree sequence.

## 6 Discussion

The Ancestral Recombination Graph (ARG) and the Sequential Markov Coalescents SMC and SMC’ are three different models performing the same goal, namely coupling genealogies at all genomic positions of a multiple sequence alignment (MSA). The latter two are Markovian approximations of the former, with transition mechanisms known as the *prune-and-regraft transitions* (Definition 2.2 and Figure 1).

We made a distinction, which is valid for all models, between the *continuous tree sequence* and the *discrete tree sequence* along the MSA. The continuous tree sequence, sometimes called jump process (Terhorst, 2026), is the succession of genealogies labeled by genomic position; the discrete tree sequence, sometimes called jump chain, follows these genealogies as labeled by their non-recombined segment. In other words, the continuous tree sequence maps the trees of the discrete tree sequence onto the right segments along the genome. Sampling a tree from the continuous tree sequence is equivalent to sampling the genealogy of a randomly picked genomic position; sampling a tree from the discrete tree sequence is equivalent to sampling the genealogy of a randomly picked non-recombined segment.

In this article, we presented new theoretical developments about the Sequential Markov Coalescents SMC and SMC’. We assumed a standard neutral model with possibly time-varying effective population size and further assumed that mutation and recombination rates are constant over time and across the sequence. We denoted by **P** the law of the coalescent of *n* individuals in the absence of recombination, and by **P**^*⋆*^ the length-biased coalescent (Definition 2.1). Sampling according to **P**^*⋆*^ proceeds in three steps: 1) sample i.i.d. trees under **P**, 2) weight each tree by its total length and 3) resample according to the weights (Figure 2).

First, we characterized the stationary distribution of the genealogies sampled over the discrete tree sequence, segment by segment (Section 3). We showed that **P**^*⋆*^ is invariant under the prune-and-regraft transition mechanism (Proposition 3.2), so that **P**^*⋆*^ is this stationary distribution (Proposition 3.6), under both SMC and SMC’ (allowing for hidden recombination events in SMC’). Only after proving this invariance were we able to prove the expected result that **P** is the stationary distribution of the continuous tree sequence (Proposition 3.3). A proof of this fundamental property of SMC and SMC’ seems to have so far been missing from the literature, apart from the case *n* = 2 (Li and Durbin, 2011) and the case of a constant population size (Zheng *et al*., 2014, Supp SI). The fact that a marginal genealogy follows **P** has traditionally been seen as a straightforward consequence of the construction (McVean and Cardin, 2005; Marjoram and Wall, 2006). However, the verbal arguments used to justify this fact, by comparison with the ARG, are not convincing and would require a real effort to formalize (see Remark 3.4). In the present work, we first showed that **P**^*⋆*^ is invariant by prune-and-regraft (stationary for the discrete tree sequence) and then deduced that **P** is stationary for the continuous tree sequence. This result actually provides a theoretical justification for the use of SMC and SMC’ as approximations of the coalescent with recombination. Such approximations are used in many efficient inference methods and software packages, including PSMC, MSMC, and, more recently, SINGER and PHLASH (Li and Durbin, 2011; Schiffels and Durbin, 2014; Deng *et al*., 2025; Terhorst, 2025).

In passing, we also provided a nice, simple result about the number of mutations falling on a non-recombined segment, showing that this number is geometrically distributed and independent of tree length (Proposition 3.8): shallow trees are supported by long segments with a low density of SNPs and deep trees are supported by short segments with a high density of SNPs, in such a way that the number of SNPs is on average (and even in law) the same on each segment.

Then, we studied the merged tree sequence under SMC’, which amounts to ignoring repeats (due to hidden recombination events) in the discrete tree sequence (Section 3.4). We gave explicit expressions for the probability *q*(*T*) of a hidden recombination event in *T* (Proposition 3.11) and characterized the stationary distribution of the merged tree sequence in terms of *q*(*T*) (Proposition 3.14). See Remark 3.12 for references to previous work.

Using the ergodicity of the tree sequence, we express the predicted value of genome-wide summary statistics as the expectation of a simple functional of a single tree distributed under **P** or **P**^*⋆*^ (Section 4). We derived these expressions for different examples of key summary statistics, like the genome-wide single-site frequency spectrum (SFS), and the genome-wide double-mutant frequency spectrum (DMFS).

As minutely specified by Equations (17) to (26), there are several ways of computing both the empirical, genome-wide frequency spectrum and its theoretical expected value: (1) for the genome-wide frequency spectrum: (i) counting successive mutations with given frequency along the sequence, (ii) measuring edge lengths of the successive trees, or (iii) measuring edge lengths and span of non-recombined segments; (2) for its theoretical expected value: (i) using the location of a uniform mutation in a random tree, or (ii) the edge lengths of the random tree.

Finally, we expanded on simulation algorithms (Section 5) and showed how to go from trees sampled under **P** to trees sampled under **P**^*⋆*^ and conversely, by reweighting trees depending on their length, and how to go from the merged to the discrete tree sequence, by augmenting the merged tree sequence with hidden recombination events. We illustrated the differences between all of these sampling procedures with the distribution of the time to most recent common ancestor (TMRCA) and with the standard site frequency spectrum (SFS) and the double-mutant frequency spectrum (DMFS).

Now, let us comment on the bias we expect to observe when there is a mismatch between the method used and the metric intended to be measured. Let us first put aside the case of metrics obtained from mutation counts, which we treat in a second step.

For any statistic *v*(*T*) (e.g., *v* = TMRCA) computed from a mere tree *T* , averaging the values *v*(*T*_*i*_) to successive trees *T*_*i*_ of the discrete tree sequence yields **E**(*λ*(*T*)*v*(*T*)), up to some constant multiplicative factor (henceforth abbreviated as u.c.m.f.). In other words, the discrete tree sequence places weight 1 on each tree *T*_*i*_, and the continuous tree sequence places weight 1*/λ*(*T*_*i*_) on *T*_*i*_. This explains the over-representation of deep trees in the discrete tree sequence, and the factor *λ*(*T*) in **E**(*λ*(*T*)*v*(*T*)). This length bias can be observed when plotting the TMRCA distribution sampled over non-recombined segments (see Figure 3), or when considering linkage disequilibrium per non-recombined segment averaged across the genome (Kerdoncuff *et al*., 2023).

In order to obtain an estimate of **E**(*v*(*T*)), one must instead average the values Δ_*i*_*v*(*T*_*i*_), where Δ_*i*_ is the span of the non-recombined segment supporting *T*_*i*_. As the expected value of Δ_*i*_ conditional on *T*_*i*_ is inversely proportional to local tree length *λ*(*T*_*i*_) this amounts to averaging the values of *v* along the continuous tree sequence, or equivalently, average the values *v*(*T*_*i*_)*/λ*(*T*_*i*_), again u.c.m.f.

This mismatch has a concrete impact on demographic inference. Suppose for instance that the ancestral population size *N*_*e*_(*t*) is estimated from the distribution of the time to the most recent common ancestor (TMRCA), as in PSMC-type approaches (Li and Durbin, 2011). If the TMRCA is averaged tree by tree over the discrete tree sequence rather than position by position, the estimator converges to **E**(*λ*(*T*)*v*(*T*))*/***E**(*λ*(*T*)) instead of **E**(*v*(*T*)), where *v*(*T*) is the TMRCA of *T* . Deep trees, whose coalescences are old, are then over-represented in proportion to their genomic span, so ancient coalescence times are systematically over-weighted: one infers a larger and older ancestral *N*_*e*_, and, by compensation, a distorted picture of recent demographic changes.

When counting SNPs, as is the case for genome-wide SFS, the situation is a bit specific. The average number of SNPs that fall into some specific region V(*T*_*i*_) of *T*_*i*_ (e.g., V(*T*) = *σ*_*m*_(*T*) when counting SNPs with frequency *m/n*) for all successive trees *T*_*i*_ of the discrete tree sequence can be seen (1) from the lens of edge lengths: it is the average value of Δ_*i*_*λ*(V(*T*_*i*_)) (u.c.m.f.); and (2) from the lens of SNPs: recalling that the number of SNPs on a non-recombined segment is independent of local tree length, this average is the probability that a uniform mutation in *T* falls into V(*T*), where *T* has law **P**^*⋆*^ (u.c.m.f.). From both viewpoints, this average is the expected value of *λ*(V(*T*))*/λ*(*T*) under **P**^*⋆*^, that is,

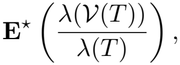

which is equal (u.c.m.f.) to **E** (*λ*(V(*T*))). This result should not be interpreted as an absence of bias, but rather as the bias, or product, by *λ*(*T*), of the length share of *T* represented by V(*T*): the length bias compensates for the division by *λ*(*T*) in the expression of the share. In particular, the height of bin *m* in the expected frequency spectrum (SFS) is **E** (*λ*(*σ*_*m*_(*T*))). This reasoning justifies why the height of bin *m* in the SFS is not the *probability* that a uniform mutation has frequency *m/n*, but the *expected total length* of the edges subtending *m* tips.

Similarly, the average number of pairs of SNPs per segment that fall into some specific region V(*T*_*i*_ × *T*_*i*_) of *T*_*i*_ × *T*_*i*_, (e.g., 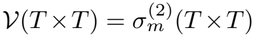) when counting double mutants with frequency *m/n*) for all successive trees *T*_*i*_ of the discrete tree sequence, is (1) the average value of 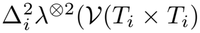(u.c.m.f.); and (2) the probability that two independent uniform mutations in *T* fall into V(*T* × *T*), where *T* has law **P**^*⋆*^ (u.c.m.f.). From both viewpoints, this average is the expected value of *λ*^⊗2^(V(*T* × *T*))*/λ*(*T*)^2^ under **P**^*⋆*^, that is,

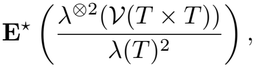

which is equal (u.c.m.f.) to

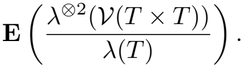

Again, this result should not be interpreted as a bias in the opposite direction (dividing instead of multiplying by *λ*(*T*)), but rather as a bias, or product, by *λ*(*T*), of the area share of *T* × *T* represented by V(*T* × *T*): the length bias therefore compensates for only one factor of *λ*(*T*). In particular, the height of bin *m* in the DMFS is 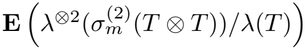 . This result opens the possibility of adapting proofs about 2-SFS statistics previously derived under the Kingman coalescent to the coalescent with recombination (Fu, 1995; Ferretti *et al*., 2018).

Note that under SMC’, the same procedures apply to the merged tree sequence. Like for the discrete tree sequence, weighting the statistic of *T*_*i*_ by non-recombined segment span Δ_*i*_ allows us to recover a distribution compatible with **P**. When computing the SFS from edge lengths averaged over trees rather than from SNP counts, the same weighting scheme must also be applied, as well as when computing products of edge lengths for two-locus statistics within non-recombined segments or between adjacent ones. Such statistics should therefore not be computed by averaging over non-recombined segments with equal weights.

Our results clarify that different ways of extracting tree information from a tree sequence correspond to different sampling schemes, and therefore to different effective genealogical laws. Sampling trees at regularly spaced genomic positions (e.g. per base-pair or fixed windows, as by Liang and Terhorst, 2026) is a position-based scheme and therefore targets the standard coalescent law **P**, whereas sampling trees along the discrete tree sequence corresponds to tree-based sampling and induces the biased law **P**^*⋆*^. Therefore, to recover the **P** law from trees sampled tree by tree, one must reweight them by their segment span or by the inverse of their total length.

Our study focuses on true latent tree sequences rather than on tree sequences inferred from sequence alignments; the statistical distortions associated with the latter remain poorly understood.

Our results also rely on the assumption that mutation rate and recombination rate are homogeneous along the sequence. Let us examine when we can relax this assumption. Note that measuring physical distance in centiMorgan (by a continuous distortion of the sequence) results in a constant recombination rate, but in a variable mutation rate (if not already so). If we assume that each of these rates is variable across positions, but stick with the realistic approximation that at any given position, the rate is constant over time, most of the key results remain true. First, conditional on a recombination (or mutation) event occurring at a given position *x*, the point in the tree *T* (*x*) that is hit is, thanks to time-homogeneity of rates, uniformly distributed in the tree. As a consequence, the prune-and-regraft transition mechanisms *p*(*T, dτ*) and *p*^′^(*T, dτ*) remain the same, and Proposition 3.2 still holds: the length-biased distribution **P**^*⋆*^ remains invariant by prune-and-regraft and is therefore still the stationary distribution of the discrete tree sequence. Similarly, the proof of Proposition 3.3 is based on the fact that **P** is invariant for the infinitesimal generator of the continuous tree sequence, with transition rate *r*(*T, dτ*) = *ρ λ*(*T*) *p*(*T, dτ*); the only novelty is that *ρ* now depends on *x*, which has no effect on this invariance, so that **P** is still the stationary distribution of the continuous tree sequence. Provided that the recombination and mutation rates do not fall too low, the tree sequences also remain ergodic, so that statements on genome-wide averages that concern functionals of the tree (e.g., TMRCA), as well as those based on mutation counts (mutations remaining uniformly distributed), remain true. In reality, the span *L* of the sequence is finite, and this span is required, for the result to hold, to be all the larger as the rates take low values. What is lost is the finer joint structure. Statements on segment spans are no longer true as such: Propositions 3.6 and 3.7 describe the joint distribution of a tree and the span of the segment that supports it, and since the tree marginal distributions do not change, these statements can be adapted to a space-dependent version where the segment span has a variable hazard rate. Likewise, Proposition 3.8 regarding the geometric number of mutations per segment no longer holds: over a segment (*a, b*) the number of mutations is Poisson with parameter 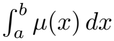, but integrating over *a* or *b* does not give a specifically nice expression.

As a mathematical object, the tree sequence is of deep theoretical interest. Future work could for example tackle generalizations of the results of Terhorst (2026) obtained for *n* = 2 and regarding the decay rate in total variation distance. It could also concern the construction and study of the tree sequence as *n* → ∞ (in which case recombination events are dense on the sequence, since the total length of the coalescent is infinite).

Overall, our results provide a rigorous foundation for understanding the genealogical properties of SMC and SMC’ tree sequences and their implications for genome-wide statistics. Beyond characterizing their stationary distributions, we establish how different sampling procedures shape the interpretation of genealogical and mutational summaries, and how these effects can be accounted for. This framework may prove useful both for revisiting existing tree-sequence-based analyses and for developing future inference methods.

## Acknowledgments

GA and AO thank the Fédération Nationale des Chasseurs for its financial support. We thank Denis Roze, John Novembre and Mariadaria K Ianni-Ravn for helpful discussions.

## AI statement

The authors made no use of generative AI, except for language proofing.

## 7 Supplementary Information I: Mathematical proofs

### 7.1 Proof of Proposition 3.2

Let us first define two stochastic operations on trees.

#### Definition 7.1.

*For any n, we let T*_*n*_ *denote a coalescent tree with n tips and law* **P**. *We define*

- *The random tree α*(*T*_*n*_) *with n* + 1 *tips obtained from T*_*n*_ *by adding a tip and connecting it to T*_*n*_ *by following the coalescent rule;*
- *The random tree ω*(*T*_*n*_) *with n* − 1 *tips obtained from T*_*n*_ *by removing a uniformly chosen tip of T*_*n*_ *and the external edge connecting it to the rest of the tree*.

We now recall a fundamental result called *sampling consistency* of the coalescent.

#### Lemma 7.1.

*The tree α*(*T*_*n*_) *has the same law as T*_*n*+1_ *and the tree ω*(*T*_*n*_) *has the same law as T*_*n*−1_.

This lemma has the following consequence.

#### Corollary 7.2.

*Set R* := *α* ∘ *ω and R*^′^ := *ω* ∘ *α (where we can impose that the tip removed by ω is not the tip that was added by α). Then the random trees R*(*T*_*n*_) *and R*^′^(*T*_*n*_) *both have the same law as T*_*n*_.

Next, we seek to generalize the maps *R* and *R*^′^ to *R*_*s*_ and *R*^′^_*s*_ for any real number *s* ≥ 0. To this end, we need to introduce come notation.

Let *T* be a tree with *n* tips labelled by 1, … , *n*. We assume that each edge in *T* is labelled, for example by the subset of {1, … , *n*} containing all labels of tips descending from it. Then each point in *T* is labelled by (*s, κ*), where *s* is a time and *κ* is the label of a lineage present at time *s*. For any time *s* ≥ 0, we define respectively the part of *T* below time *s* and the part of *T* above time *s*, as

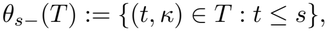

and

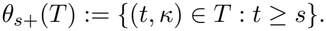

We can now define *R*_*s*_ and 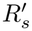 as follows. Applying *R*_*s*_ (resp. *R*^′^_*s*_) to *T* consists in applying *R* (resp. *R*^′^) to *θ*_*s*+_(*T*) (and simply connecting the new lineage at time *s* to the disconnected lineage of *θ*_*s*−_(*T*)).

Applying the corollary to the coalescent tree with inhomogeneous coalescence rate (*h*(*s*+*t*); *t* ≥ 0) implies that *R*_*s*_(*T*) and 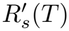 have the same law as *T* conditional on *θ*_*s*−_(*T*).

Now if *s* is the time at which a lineage is disconnected at a transition of the tree sequence, then the action of the prune-and-regraft transition under SMC is *R*_*s*_ while under SMC’ it is 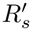 . This is in essence the reason why Proposition 3.2 holds.

- Let us be more specific. Starting from a given tree *T* , the transition kernels *p*(*T*, ·) and *p*^′^(*T*, ·) consist in Drawing uniformly on *T* a point *Z* = (*s, κ*).
- Disconnecting the lineage *κ* at *Z* and regraft it by following the coalescent rule, excluding the ancestral lineage above *Z* in the case of SMC and including it in the case of SMC’.

This is equivalent to:

- Drawing *s* according to the probability density 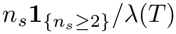;
- Applying *R*_*s*_ to *T* in the case of SMC and 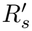 in the case of SMC’.

Then setting *a* := 1*/***E**(*λ*(*T*)), we get

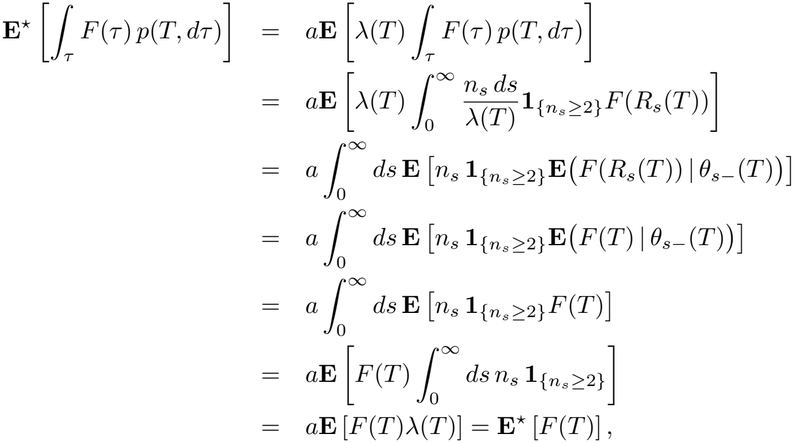

which ends the proof, since the same holds replacing *R*_*s*_ with *R*^′^_*s*_.

### 7.2 Alternative proof of Propositions 3.6 and 3.7

Here, we give an alternative proof of the relationship between the stationary distributions of the discrete and continuous tree sequences. We denote by ℰ and *E*, respectively, the expectation associated with the stationary distribution of the continuous tree sequence, respectively, of the discrete tree sequence.

Let *F* be a bounded measurable functional on [0, ∞)× (space of trees with *n* labelled tips). By definition,

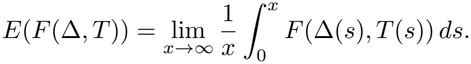

Decomposing the integral over successive non-recombined segments, we obtain

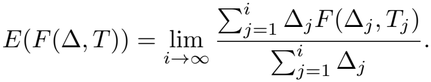

By the Ergodic Theorem,

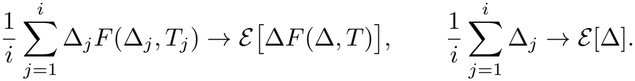

Therefore,

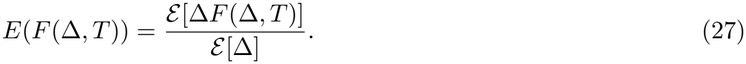

Taking *F* = 1*/*Δ, we obtain

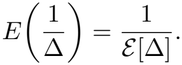

Replacing *F* by *F/*Δ, we deduce

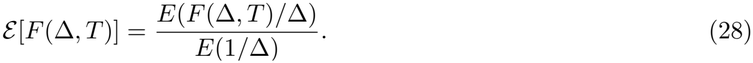

Now if we assume Proposition 3.6, we can prove Proposition 3.7 by using Equation (27). Conversely, if we assume Proposition 3.7, we can prove Proposition 3.6 by using Equation (28).

In the latter case for example, Proposition 3.7 yields

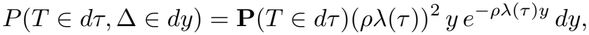

so that

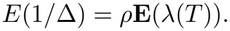

Now thanks to (28),

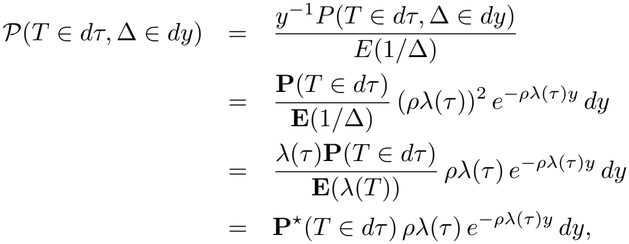

which yields the result of Proposition 3.6 and concludes the example.

### 7.3 The case *n* = 2 (PSMC)

In the case where *n* = 2, *T* is characterized by its time *A*(*T*) to the most recent common ancestor (MRCA), with *λ*(*T*) = 2*A*(*T*). The prune-and-regraft transitions on trees then boil down to transition probabilities on real numbers (times to MRCA), that we briefly study here (PSMC).

#### 7.3.1 Constant demography

Here we characterize the transition probabilities *p* and *p*^′^ in the case when *h* ≡ 1. We start with a time to MRCA *A*_0_, and we seek to characterize the law of the next time to MRCA *A*_1_ in the discrete tree sequence.

For SMC, we first throw a uniform point *Z* = *UA*_0_ in (0, *A*_0_), where *U* is uniform in (0, 1), and then add to *Z* a coalescence time *V* , exponentially distributed with parameter 1. The new time to MRCA *A*_1_ is then characterized by the equality in law

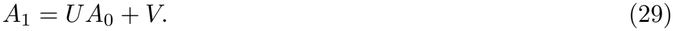

It is easy to see, and will be done in the general, time-inhomogeneous case in the next paragraph, that if *A*_0_ has law **P**^*⋆*^, then *A*_1_ also has, which is a special case of Proposition 3.2 when *n* = 2 and the demography is constant. Indeed, under **P**, *A*_0_ has the law of an exponential r.v. with parameter 1, so that under **P**^*⋆*^, *A*_0_ has density *xe*^−*x*^, which is also the law of *V*_1_ + *V*_2_, where *V*_1_ and *V*_2_ are two independent exponential r.v. with parameter 1, so that

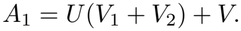

Now it is easily seen that *V* ^′^ := *U* (*V*_1_ + *V*_2_) has the same law as *V* (exponential with unit rate), so that *A*_1_ = *V* + *V* ^′^, and *A*_1_ has the same law as *A*_0_.

For SMC’, the situation is a bit trickier. We also throw a uniform point *Z* = *UA*_0_ in (0, *A*_0_), where *U* is uniform in (0, 1). Then we let *V*_0_, *V*_1_ be two independent, exponentially distributed random variables with parameter 1, embodying respectively, the coalescence (time) to the ‘leg’ where the lineage is cut (for times *< A*_0_), and the coalescence (time) to the rest of the tree (one lineage made of two edges: the other leg for times *< A*_0_, and the ancestral lineage for times *> A*_0_). If *Z* +*V*_0_ *< A*_0_ and *V*_0_ *< V*_1_, then the lineage coalesces on itself and *A*_1_ = *A*_0_. Otherwise *A*_1_ = *Z* + *V*_1_. This characterizes *A*_1_.

#### 7.3.2 Invariance of the length-biased distribution for PSMC

We seek to show that, under PSMC with possibly time-inhomogeneous demography, **P**^*⋆*^ is again invariant by the prune-and-regraft transition mechanism probability *p*, which consists in proving Proposition 3.2 in the special case *n* = 2.

Recall that under **P**,

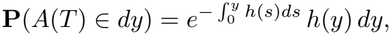

so that writing *c* := 1*/***E**(*A*(*T*)), we get

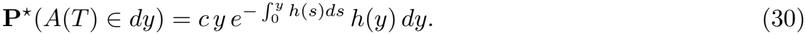

Here, the transition kernel *p* from *A*_0_ to *A*_1_ is similar as, but more general than (29). We first throw a uniform point *Z* = *UA*_0_ in (0, *A*_0_) and then conditional on *Z* = *z, A*_1_ has the law of *A*_0_ conditional on being larger than *z*, that is

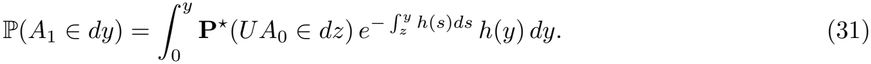

Actually, it is well-known, but will be shown below, that

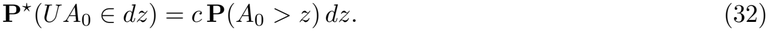

From (31) and (32), we get

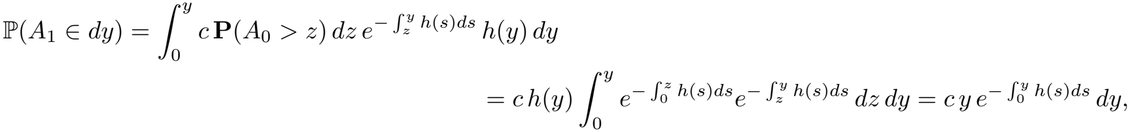

which shows, by comparing with (30) that *A*_1_ follows **P**^*⋆*^.

The proof ends proving (32). Indeed,

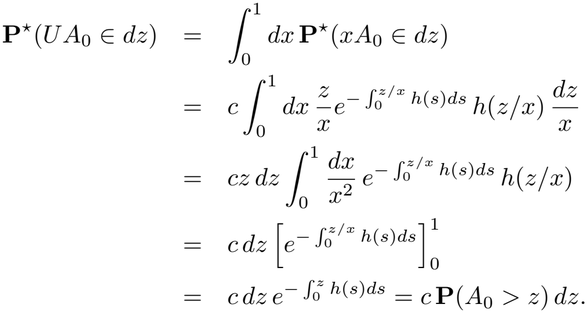

### 7.4 Single-site genome-wide averages

#### 7.4.1 Proof of Proposition 4.2

We let *B*_*ij*_ denote the set of carriers of the *j*-th mutation in the *i*-th non-recombined segment (*X*_*i*−1_, *X*_*i*_). As a consequence, the quantity in the statement is also

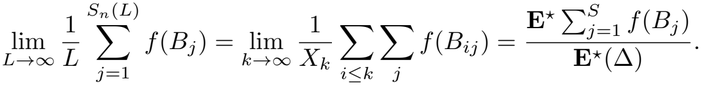

Next because *S* is independent of *T* and has expectation *μ/ρ*, we get

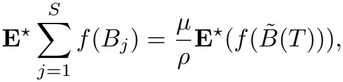

so that

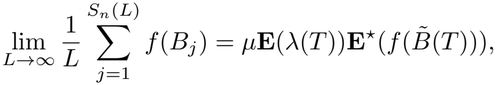

where we used Proposition 3.6 which ensures that

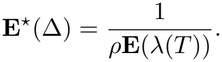

The next equality in the statement can be obtained recalling that for any functional *F* , **E**^*⋆*^(*F* (*T*)) = **E**(*λ*(*T*)*F* (*T*))*/***E**(*λ*(*T*)).

The result can also be obtained thanks to the continuous tree sequence, by writing 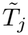 for the tree at segregating site *j*, so that

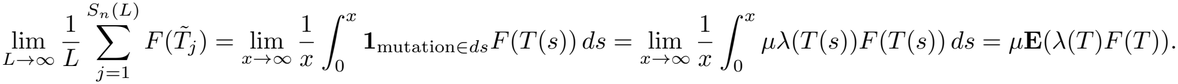

Applying this result to the particular case of functionals of mutation carrier sets, we get

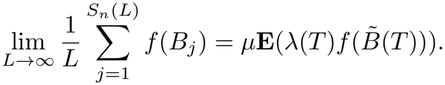

The limit result for the average density of mutations is obtained by taking *f* = 1 in the first statement. The limit result for the number *R*_*n*_(*L*) of non-recombined segment c follows from a similar reasoning as in the beginning of this proof, namely

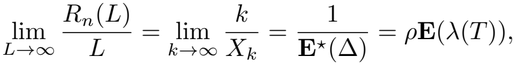

which ends the proof.

#### 7.4.2 Proof of Corollary 4.4

##### Notation 7.3.

*For any points x and y in T* , *we write x* ≺ *y if x is an ancestor of y. For any point x in T* , *we denote by ν*(*x*) *the number of tips it has in its descendance, so that*

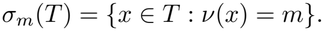

We apply Proposition 4.2 to the function *f*_*m*_. First, because 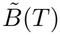 is the set of tips carrying a mutation uniformly distributed in *T* , we have

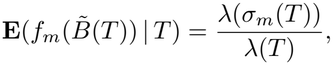

so that

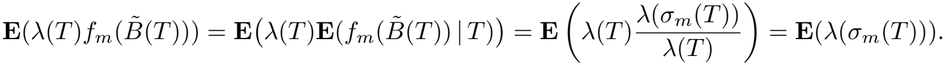

Now multiplying by *m/n* and summing over *m*, we get

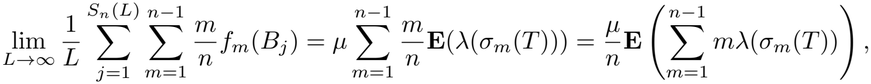

so it is sufficient to prove that for any fixed, ultrametric tree *T* ,

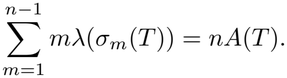

Now

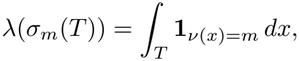

so that

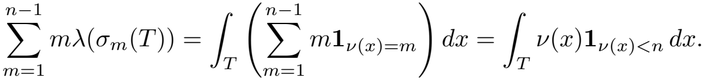

Next

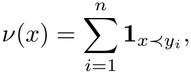

where *y*_*i*_ is the tip node labelled *i*, so that

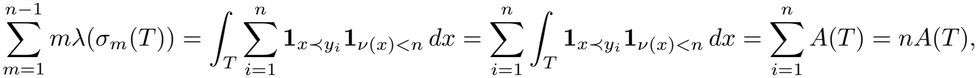

because 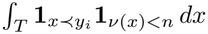 is the length of the path going from the MRCA to tip *i*, which is *A*(*T*) for any *i*. The last result in the statement stems from the fact that *S*_*n*_(*L*)*/L* converges to *μ***E**(*λ*(*T*)).

### 7.5 Two-site genome-wide averages

#### 7.5.1 Proof of Proposition 4.5

Here again, we let *B*_*ij*_ denote the set of carriers of the *j*-th mutation in the *i*-th non-recombined segment (*X*_*i*−1_, *X*_*i*_). As a consequence, the first quantity in the statement is

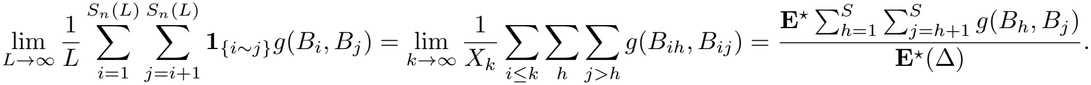

Next because *S* is independent of *T* and is geometric with success probability *ρ/*(*μ* + *ρ*), the expectation of

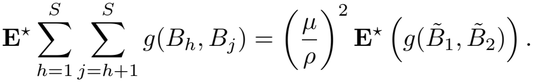

Recalling that **E**^*⋆*^(Δ) = 1*/*(*ρ***E**(*λ*(*T*))) yields the result.

#### 7.5.2 Proof of Corollary 4.6

##### Notation 7.4.

*Let e, e*^′^ *be any edges of T and let z be any element of T* . *We will slightly abuse notation by writing*

*ν*(*e*) *for the number of tips in the descendance of e*,

*T*_*m*_ *for the set of edges e of T such that ν*(*e*) = *m*,

*e* ≺ *z if x* ≺ *z for any x* ∈ *e*,

*z* ≺ *e if z* ≺ *x for any x* ∈ *e and*

*e* ≺ *e*^′^ *if x* ≺ *y for all* (*x, y*) ∈ *e* × *e*^′^. *Note that if e* ≺ *e*^′^, *then necessarily e*≠ *e*^′^.

We now prove Corollary 4.6. We apply the first statement of Proposition 4.5 to the function *g*_*m*_. First note that two bipartitions *B*_1_, *B*_2_ induced by mutations fallen at *U*_1_, *U*_2_ ∈ *T* satisfy |*B*_1_ ∩ *B*_2_| = *m* iff (*U*_1_, *U*_2_) belongs to edges (*e*_1_, *e*_2_) such that

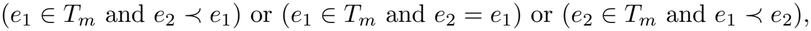

which has length

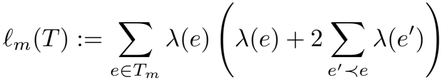

Second, because 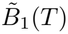 and 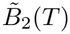 are the sets of tips carrying two independent mutations uniformly distributed in *T* , we have

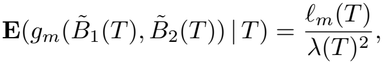

so that

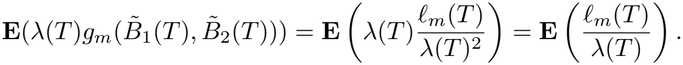

Now multiplying by *m/n* and summing over *m*, we get

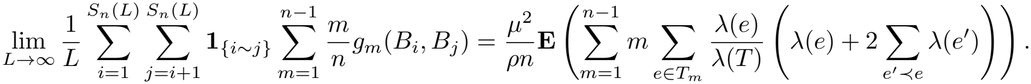

Then it is sufficient to prove that

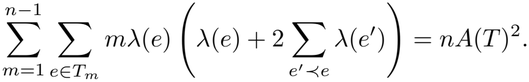

As in the proof of Corollary 4.4, note that

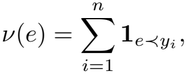

where *y*_*i*_ is the tip node labelled *i*. If we denote by *E* the set of edges of *T* excluding the root edge, then we get

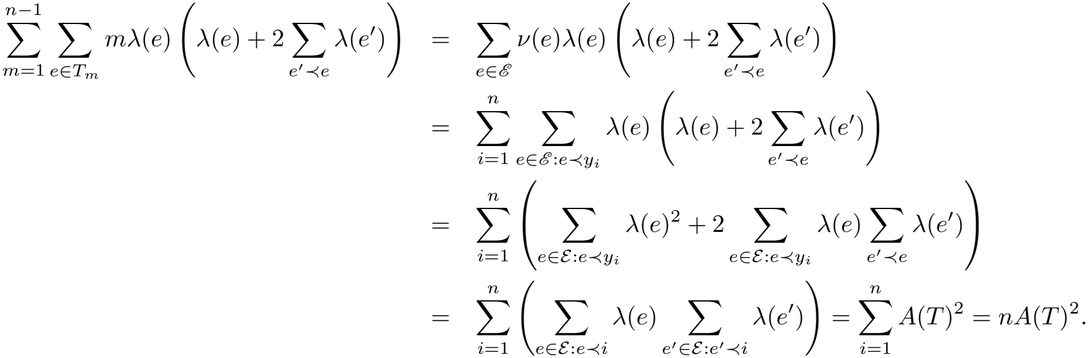

The last statement is obtained recalling that *R*_*n*_(*L*)*/L* converges to *ρ***E**(*λ*(*T*)).

#### 7.5.3 Mutations on different segments

Last, we consider extensions of Proposition 4.2 to Two-locus functionals of bipartitions where pairs of mutations belong to two *adjacent* non-recombined segments. For any pair *i < j* of mutations, we write *i ▷ j* if *i* and *j* belong to adjacent recombining segments.

##### Proposition 7.5.

*We have*

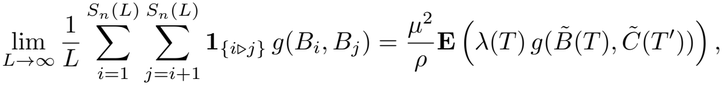

*where* (*T, T* ^′^) *follows the law, simply denoted* **P**^*⋆*^, *of* (*T*_*i*_, *T*_*i*+1_) *at stationarity, and* 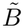*(resp* 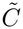*) denotes the (random) set of carriers of a mutation uniformly distributed in T (resp. in T* ^′^).

The proof follows the same line as for Proposition 4.5. The only difference lies in computing the expectation of *SS*^′^, instead of the expectation of *S*(*S* − 1)*/*2, which also equals (*μ/ρ*)^2^.

## Notes

### Competing Interest Statement

The authors have declared no competing interest.

### Summary of Updates

Correction of typographical errors in the abstract

## References

Achaz, G., 2009 Frequency spectrum neutrality tests: one for all and all for one. Genetics 183: 249–258.

Cannings, C., 1974 The latent roots of certain markov chains arising in genetics: a new approach, ii. Further haploid models. Advances in Applied Probability 7: 264–282.

Carmi, S., P. R. Wilton, J. Wakeley, and I. Pe’er, 2014 A renewal theory approach to ibd sharing. Theoretical Population Biology 97: 35–48.

Chen, G. K., P. Marjoram, and J. D. Wall, 2009 Fast and flexible simulation of dna sequence data. Genome research 19: 136–142.

Deng, Y., R. Nielsen, and Y. S. Song, 2025 Robust and accurate Bayesian inference of genome-wide genealogies for hundreds of genomes. Nature Genetics 57: 2124–2135.

Deng, Y., Y. S. Song, and R. Nielsen, 2021 The distribution of waiting distances in ancestral recombination graphs. Theoretical Population Biology 141: 34–43.

Diamantidis, D., W.-T. L. Fan, M. Birkner, and J. Wakeley, 2024 Bursts of coalescence within population pedigrees whenever big families occur. Genetics 227: iyae030.

Eriksson, A., B. Mahjani, and B. Mehlig, 2009 Sequential markov coalescent algorithms for population models with demographic structure. Theoretical Population Biology 76: 84–91.

Ethier, S. N., and R. C. Griffiths, 1990 On the two-locus sampling distribution. Journal of Mathematical Biology 29: 131–159.

Ewens, W. J., 1972 The sampling theory of selectively neutral alleles. Theoretical population biology 3: 87–112.

Ferretti, L., A. Klassmann, E. Raineri, S. E. Ramos-Onsins, T. Wiehe, et al., 2018 The neutral frequency spectrum of linked sites. Theoretical Population Biology 123: 70–79.

Fisher, R. A., 1949 The theory of inbreeding . Oliver and Boyd, Edinburgh.

Fu, Y. X., 1995 Statistical properties of segregating sites. Theor Popul Biol 48: 172–97.

Fu, Y.-X., and W.-H. Li, 1993 Statistical tests of neutrality of mutations. Genetics 133: 693–709.

Golding, G. B., 1984 The sampling distribution of linkage Disequilibrium. Genetics 108: 257–274.

Griffiths, R. C., and P. Marjoram, 1996 Ancestral inference from samples of dna sequences with recombination. Journal of computational biology 3: 479–502.

Griffiths, R. C., and P. Marjoram, 1997 An ancestral recombination graph. In Progress in population genetics and human evolution. Springer, 257–270. Progress in population genetics and human evolution; Conference date: 01-01-1997.

Gutenkunst, R. N., R. D. Hernandez, S. H. Williamson, and C. D. Bustamante, 2009 Inferring the joint demographic history of multiple populations from multidimensional SNP frequency data. PLoS genetics 5: e1000695.

Hein, J., M. Schierup, and C. Wiuf, 2004 Gene genealogies, variation and evolution: a primer in coalescent theory . Oxford University Press, USA.

Hobolth, A., and C. Wiuf, 2009 The genealogy, site frequency spectrum and ages of two nested mutant alleles. Theoretical Population Biology 75: 260–265.

Hudson, R. R., 1983 Properties of a neutral allele model with intragenic recombination. Theoretical Population Biology 23: 183–201.

Hudson, R. R., 1985 The sampling distribution of linkage Disequilibrium under an inifinite allele model without selection. Genetics 109: 611–631.

Hudson, R. R., et al., 1990 Gene genealogies and the coalescent process. Oxford surveys in evolutionary biology 7: 44.

Ishida, Y., and A. Rosales, 2020 The origins of the stochastic theory of population genetics: the Wright-Fisher model. Studies in History and Philosophy of Science Part C: Studies in History and Philosophy of Biological and Biomedical Sciences 79: 101226.

Karlin, S., and H. M. Taylor, 1975 A First Course in Stochastic Processes. Academic Press, New York, 2nd edition.

Kelleher, J., A. M. Etheridge, and G. McVean, 2016 Efficient coalescent simulation and genealogical analysis for large sample sizes. PLoS computational biology 12: e1004842.

Kelleher, J., Y. Wong, A. W. Wohns, C. Fadil, P. K. Albers, et al., 2019 Inferring whole-genome histories in large population datasets. Nature Genetics 51: 1330–1338.

Kerdoncuff, E., M. K. Ianni-Ravn, D. Roze, J. Novembre, A. Lambert, et al., 2023 How demography shapes linkage disequilibrium with or without recombination.

Kerdoncuff, E., A. Lambert, and G. Achaz, 2020 Testing for population decline using maximal linkage disequilibrium blocks. Theoretical Population Biology 134: 171–181.

Kimura, M., 1983 The neutral theory of molecular evolution. Cambridge University Press.

Kingman, J. F., 1982a On the genealogy of large populations. Journal of Applied Probability 19: 27–43.

Kingman, J. F. C., 1982b The coalescent. Stochastic Processes and their Applications 13: 235–248.

Korfmann, K., T. P. P. Sellinger, F. Freund, M. Fumagalli, and A. Tellier, 2024 Simultaneous inference of past demography and selection from the ancestral recombination graph under the beta coalescent. Peer Community Journal 4.

Li, H., and R. Durbin, 2011 Inference of human population history from individual whole-genome sequences. Nature 475: 493–496.

Liang, J., and J. Terhorst, 2026 Computing coalescence rates for complex demographies and sampling configurations. bioRxiv .

Liu, X., and Y.-X. Fu, 2015 Exploring population size changes using snp frequency spectra. Nature Genetics 47: 555–559.

Loay, H., G. Bisschop, D. Setter, A. Omarjee, J. Kelleher, et al., 2026 Tuning the smc: efficient simulation and the structure of args. bioRxiv : 2026–09.

Malécot, G., 1948 Les mathématiques de l’hérédité. Masson et Cie, Paris.

Marjoram, P., and J. D. Wall, 2006 Fast “coalescent” simulation. BMC Genetics 7.

Mazet, O., W. Rodríguez, S. Grusea, S. Boitard, and L. Chikhi, 2016 On the importance of being structured: instantaneous coalescence rates and human evolution—lessons for ancestral population size inference? Heredity 116: 362–371.

McVean, G. A., and N. J. Cardin, 2005 Approximating the coalescent with recombination. Philosophical Transactions of the Royal Society B: Biological Sciences 360: 1387–1393.

McVean, G. A. T., S. R. Myers, S. Hunt, P. Deloukas, D. R. Bentley, et al., 2004 The fine-scale structure of recombination rate variation in the human genome. Science 304: 581–584.

Möhle, M., 1998 Robustness results for the coalescent. Journal of Applied Probability 35: 438–447.

Prüfer, K., F. Racimo, N. Patterson, F. Jay, S. Sankararaman, et al., 2014 The complete genome sequence of a neanderthal from the altai mountains. Nature 505: 43–49.

Ragsdale, A. P., and R. N. Gutenkunst, 2017 Inferring demographic history using two-locus statistics. Genetics 206: 1037–1048.

Rasmussen, M. D., M. J. Hubisz, I. Gronau, and A. Siepel, 2014 Genome-wide inference of ancestral recombination graphs. PLOS Genetics 10: 1–27.

Ross, S. M., 2014 Introduction to probability models. Elsevier.

Schiffels, S., and R. Durbin, 2014 Inferring human population size and separation history from multiple genome sequences. Nat Genet 46: 919–25.

Shlyakhter, I., P. C. Sabeti, and S. F. Schaffner, 2014 Cosi2: an efficient simulator of exact and approximate coalescent with selection. Bioinformatics 30: 3427–3429.

Simonsen, K. L., and G. A. Churchill, 1997 A Markov chain model of coalescence with recombination. Theoretical Population Biology 52: 43–59.

Speidel, L., M. Forest, S. Shi, and S. R. Myers, 2019 A method for genome-wide genealogy estimation for thousands of samples. Nature Genetics 51: 1321–1329.

Stam, P., 1980 The distribution of the fraction of the genome identical by descent in finite random mating populations. Genetical Research 35: 131–155.

Sved, J. A., 1971 Linkage Disequilibrium and homozygosity of chromosome segments in finite populations. Theor Popul Biol 2: 125–141.

Tajima, F., 1983 Evolutionary relationship of dna sequences in finite populations. Genetics 105: 437–460.

Tajima, F., 1989 Statistical method for testing the neutral mutation hypothesis by DNA polymorphism. Genetics 123: 585–595.

Tang, H., M. Coram, P. Wang, X. Zhu, and N. Risch, 2006 Reconstructing genetic ancestry blocks in admixed individuals. The American Journal of Human Genetics 79: 1–12.

Terhorst, J., 2025 Accelerated bayesian inference of population size history from recombining sequence data. Nature Genetics 57: 2570–2577.

Terhorst, J., 2026 Rates of forgetting for the sequentially Markov coalescent. arXiv preprint 2604.20629 .

Wakeley, J., 2009 Coalescent theory: an introduction. Roberts & Company Publishers.

Watterson, G. A., 1975 On the number of segregating sites in genetical models without recombination. Theoretical population biology 7: 256–276.

Wilder, A. P., M. A. Supple, A. Subramanian, A. Mudide, R. Swofford, et al., 2023 The contribution of historical processes to contemporary extinction risk in placental mammals. Science 380: eabn5856.

Wiuf, C., and J. Hein, 1999a The ancestry of a sample of sequences subject to recombination. Genetics 151: 1217–1228.

Wiuf, C., and J. Hein, 1999b Recombination as a point process along sequences. Theoretical Population Biology 55: 248–259.

Zheng, C., M. K. Kuhner, and E. A. Thompson, 2014 Bayesian inference of local trees along chromosomes by the sequential Markov coalescent. Journal of Molecular Evolution 78: 279–292.

